# Loss of Golgi stack morphology is reflected in COG complex evolution across eukaryotes

**DOI:** 10.64898/2026.12.10.772665

**Authors:** Macey Anger-Andersen, Joel B. Dacks

## Abstract

The Golgi body is a crucial nexus of the eukaryotic endomembrane system, serving to modify and sort proteins for both the secretory and endocytic systems. With its hallmark stacked cisternal morphology, it is also one of the most conserved and recognizable organelles across eukaryotic diversity. Although stacked Golgi cisternae are considered as the ancestral eukaryotic condition, several lineages have independently lost this stacked architecture. Neither the evolutionary pressures to maintain a stacked Golgi body, nor the evolutionary impact of losing this morphology are well understood. The Conserved Oligomeric Golgi (COG) complex is an eight-subunit vesicle-tethering protein assembly involved in the organelle’s trafficking and organization. It has anecdotally been observed to be poorly conserved in taxa with unstacked Golgi body morphology. This study comprehensively tested whether differences in Golgi morphology are statistically correlated with reduced COG subunit retention and increased terminal branch length of the retained subunits. COG1-8 presence was examined in ‘omics datasets across the eukaryotic tree, with taxa possessing stacked Golgi retaining significantly more COG subunits than unstacked taxa. COG-specific protein phylogenies were then generated using a manually curated species topology, and node-to-tip terminal branch lengths were normalized within each COG subunit to compare relative sequence divergence. Six of seven independent sister-clade comparisons showed higher normalized COG terminal branch lengths in unstacked lineages. Overall, taxa with unstacked Golgi showed significantly longer normalized COG terminal branch lengths than stacked taxa, while total COG presence was negatively correlated with normalized terminal branch length. Together, these results provide the first evidence that repeated transitions to unstacked Golgi architecture are associated with broader evolutionary changes in Golgi machinery, speculatively consistent with reduced evolutionary constraints on Golgi-associated machinery.

## Introduction

The Golgi apparatus serves as a central sorting core in eukaryotic cells, directing the packaging and trafficking of vesicles to destinations throughout the endomembrane system, ranging from the nuclear periphery to extracellular release (Nakano and Saraste, 2026). In human cells, its dysfunction results in a variety of diseases (Bexiga and Simpson, 2013). Across the diversity of eukaryotes, the typical morphology of the organelle consists of cisternae stacked closely together (Figure 1). Comparative genomic and ultrastructural evidence strongly suggests that the Last Eukaryotic Common Ancestor (LECA) possessed a stacked Golgi apparatus, establishing this as the ancestral eukaryotic condition (Mowbrey and Dacks, 2009; Barlow *et al*., 2018). And yet, at least seven lineages have secondarily lost this stacked architecture, resulting in dispersed cisternae (Figure 1A). Notable examples include globally impactful parasites such as *Giardia intestinalis* (Benchimol and de Souza, 2022), *Plasmodium falciparum* (Bannister *et al*., 2000), and *Entamoeba histolytica* (Talamás-Lara *et al*., 2021), as well as freeliving organisms such as the soil amoebae *Naegleria gruberi* (Herman *et al*., 2018)*, Anaeramoeba ignava* (Táborský, Pánek and Čepička, 2017) and the prominent model cell biological system of *Saccharomyces cereviseae*. However, the absence of a stacked morphology does not correlate with a shift to parasitism nor with an environmental factor such as oxygen as in the case of degeneration of mitochondria-related organelles (Roger, Muñoz-Gómez and Kamikawa, 2017).

**Figure 1:**
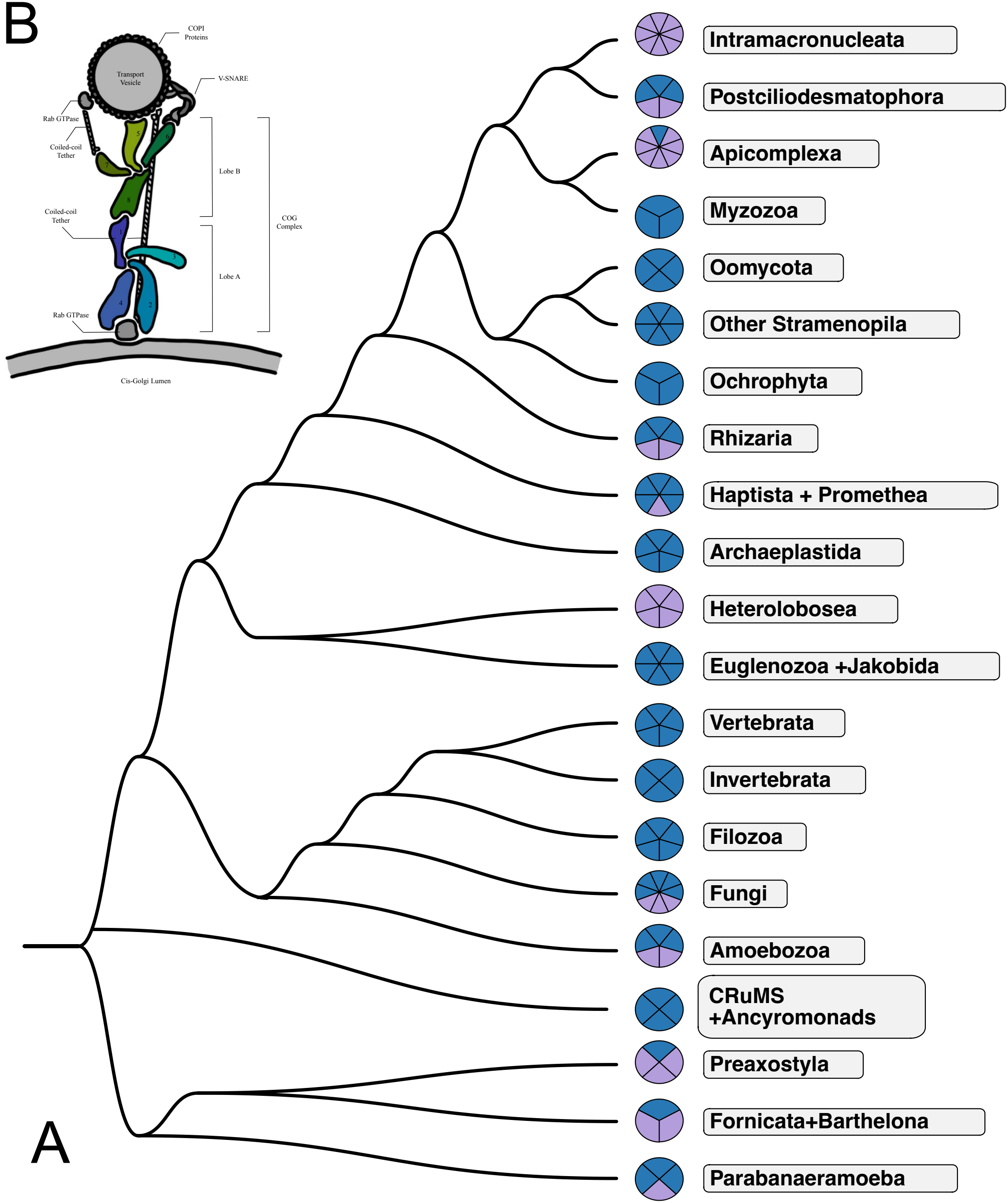
Golgi morphology across eukaryotes and COG complex structure. A) A stylized illustration of relationships between major eukaryotic lineages, per Williamson et al. 2025, Valt et al. 2025. Pies to the right correspond to species sampled (taxon names in Figure 2), here colourized by stacked (blue) vs unstacked/non-canonical morphology (purple). B) Inset cartoon illustration of the quaternary structure of the hetero-octomeric COG complex.

The mechanism of how stacked Golgi cisternae are established and maintained is somewhat controversial. Though many proteins have been implicated in this process in individual model cell biological systems, a study of 27 proteins proposed as responsible for stacking across 87 eukaryotic taxa (Barlow *et al*., 2018) failed to find any that strictly adhered to the pattern required for being necessary and sufficient. This was most consistent with a model that Golgi stacking is an emergent property based on presence of a threshold amount of protein that enables cisternal adhesion (Lee *et al*., 2014). Thus an evolutionary cell biological framework has been important in aiding understanding both the cell biology underlying Golgi morphology and the evolutionary forces at play in shaping it across eukaryotes. In studies of organelle evolution, particularly in transitions from a canonical to non-canonical or reduced state, an emphasis has been on modified protein complements across multiple facets of organelle function. In studies of mitochondria (Roger, Muñoz-Gómez and Kamikawa, 2017), and plastids (Dorrell *et al*., 2019), it has been observed that not only the proteins responsible for organelle biogenesis and maintenance are affected, but systems such as transport and associated metabolism are as well. The question of the effect of losing Golgi-stacking on Golgi-associated protein machinery has not yet been examined.

Golgi function relies on an array of specialized protein complexes that coordinate vesicle trafficking, cargo modification, and compartmental identity. Among these, the Conserved Oligomeric Golgi (COG) complex functions as an eight-subunit vesicle-tethering complex involved in the docking and fusion of Golgi-associated vesicles (Sumya and Lupashin, 2026). COG is organized into two lobes, lobe A (COG1–4) and lobe B (COG5–8), which interact with components of the Golgi trafficking machinery to coordinate vesicle tethering (Figure 1B). The complex interacts with Rab GTPases, SNAREs, and other trafficking proteins, helping to position vesicles in proximity to their target membranes for subsequent fusion. Beyond its canonical role in vesicle tethering, the COG complex may additionally contribute to Golgi organization. Experimental evidence from COG subunit knockout studies demonstrates that disruption of functional COG complexes in mammalian cells can alter Golgi cisternal organization (Marsilia *et al*., 2023), raising the possibility that COG function is intertwined with Golgi morphology.

Comparative genomic analyses of protists with divergent Golgi architectures provide further support for this relationship. In a study of 27 ciliate ‘omics datasets (Richardson and Dacks, 2022), the heterotrich ciliates with stacked Golgi encoded more subunits than those ciliates with divergent Golgi morphologies. Similarly, in Novak et al. 2023 (Novák *et al*., 2023), the three genomes of oxymonads, organisms for which no Golgi organelle has been reported, encoded no more than three subunits in any organism, as compared with seven in the genome their close sister lineage Paratrimastix. These observations led us to the prediction that eukaryotic taxa with stacked Golgi morphology should retain a larger complement of COG complex subunits than lineages with unstacked Golgi due to a selection for the COG mediated processes.

## Results

### COG Retention is Higher in Taxa with Stacked Golgi

In order to more rigorously address this hypothesis, we undertook a comprehensive survey of the COG gene complement encoded in the genomes of organisms spanning eukaryotic diversity. Building on the genomic sampling from Barlow et al 2018 (Barlow *et al*., 2018), which included sampling of taxa with stacked and unstacked Golgi morphology, we added 17 ‘omics databases of diverse organisms that have become available since that time. These were sampled from publicly available resources including JGI, EukProt, Eupath, and Uniprot (Supplementary Data 1).

An iterative search strategy was implemented to be as comprehensive as possible. For each of the COG 1-8 proteins, initial searches were performed via BLAST, using the *H. sapiens* orthologues as queries and applying a reverse best hit criterion. A second round of searching was undertaken, using the validated hits for each protein to build an HMM, and using HMMer to search for orthologues in genomes where none had been reported. Searches were also undertaken in taxa where a protein was not identified using the sequences from the most closely related taxa for which an orthologue was identified in a previous round. Finally, as an orthogonal approach to leverage community genome annotations, keyword searches for COG proteins were undertaken in the UniProt database and orthologues were validated by a RBH criterion. Details of all identified orthologues are found in Supplementary Data 1 and final subunit counts plus Golgi morphology are found in Supplementary Data 2.

Retention patterns for COG 1-8 were compared across 107 taxa (Figure 2), whereby 70 possessed stacked Golgi and 37 possessed unstacked Golgi. Taxa with stacked Golgi retained an average of 6.93 COG subunits (SD = 1.85), while taxa with unstacked Golgi retained an average of 3.00 subunits (SD = 2.70). The Welch two-sample *t*-test revealed a significant difference in total COG retention between the two morphological groups; *t*(48.18) = 7.74, *p* = 5.287e-10 (Supplementary Data 3). The mean difference between stacked and unstacked taxa was 3.96 COG subunits, with a 95% confidence interval of 2.93-4.99. Thus extensive and systematic analysis of COG complement across eukaryotic diversity statistically supports the contention that taxa with unstacked Golgi encode fewer COG subunits than those with canonical Golgi body morphologies, despite the unstacked state evolving multiple times independently.

**Figure 2:**
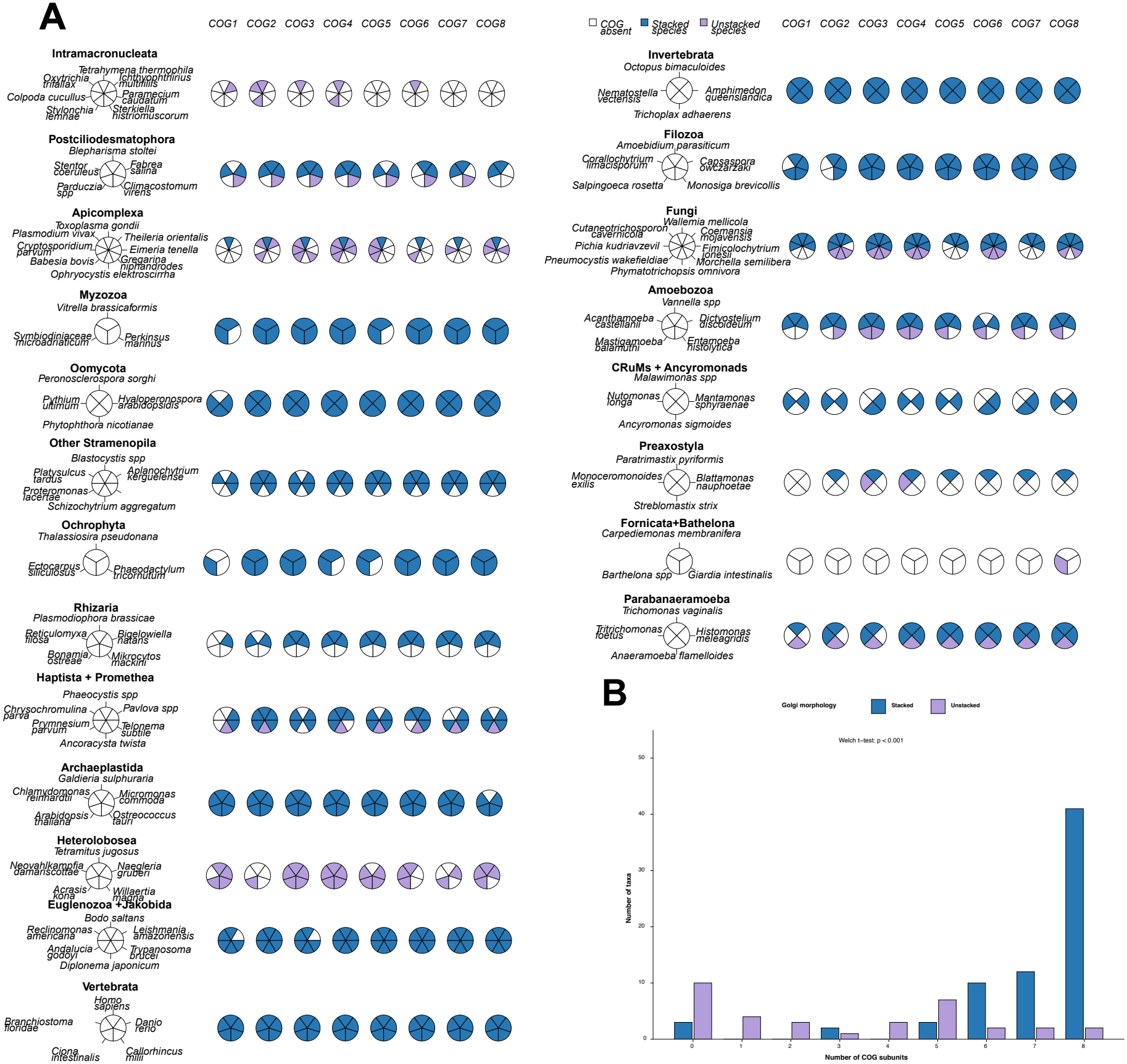
Complement of COG subunits across eukaryotes. A) Coulson plot showing detection or not of COG subunits in the taxa sampled. The relationships of the major lineages are shown in Figure 1. Pie segments correspond to the identification of an orthologue for the relevant subunit of the COG complex in the corresponding organism sampled. As in Figure 1 colourized by stacked (blue) vs unstacked/non-canonical morphology. B) Bar graph showing number of taxa sampled vs number of subunits retained per organism. Notably taxa with non-canonical Golgi morphology (purple) are left-shifted in having fewer subunits per genome, while taxa with canonical Golgi morphology are right shifted and enriched in encoding all 8 subunits.

### COG proteins from taxa with unstacked Golgi are more divergent

One possible explanation for this observation is that COG presence is causal, i.e. that it represents a stacking factor. However, counter examples to our overall trend speak against this interpretation. The failure to identify individual COG orthologues in taxa with stacked Golgi suggest that loss of COG is not necessary for loss of stacking. More convincingly the presence of large complements (complete in some cases such as Anaeramoeba, Acrasis) in organisms with unstacked Golgi bodies suggest that loss of stacking does not require loss of COG (Figure 2). Our favoured interpretation is that the unstacking of the cisternae results in a relaxation of constraints on COG function and thus on the complex itself. This is ultimately reflected by loss of the components and the lower observed overall complement. However, as an intermediate stage, the COG components may accumulate more sequence changes as the selective constraint is reduced. Thus we tested whether the proteins that are retained in taxa with unstacked Golgi show differences in terminal branch length compared with the same orthologues in taxa with stacked Golgi. This explicitly interprets sequence divergence as a proxy for increased evolutionary rate, with acknowledged caveats to this assumption explained in the Discussion.

Datasets were produced for each of the COG 1-8 proteins. Only full length protein sequences were retained for our analyses, reducing the taxonomic selection of the dataset. Nonetheless a span of eukaryotic diversity and of Golgi morphology was preserved. Initial unconstrained phylogenies were performed to identify and remove redundant paralogues or poor quality gene models, as well as to ensure that there was no obvious contamination or horizontal gene transfer (Supplementary Figure 1a-h). Phylogenetic topologies were then constrained for the individual COG 1-8 datasets, based on organismal relationships (Supplementary Figure 2a-h). Relative terminal branch-length measurements were taken and statistically assessed, yielding a total of 395 usable “species x COG terminal branch-length” measurements, from 78 species.

Because the loss of the stacked Golgi morphology took place independently, the initial approach was to assess the divergences as independent replicates within monophyletic clades. Since the taxa within each clade descend from a common ancestor, the sequence divergence is more directly reflective of evolutionary rate. The median relative terminal branch length for each group, plotted as stacked vs unstacked taxa is shown in Figure 3A. Six of the seven comparisons of taxa with stacked versus unstacked morphologies showed higher relative COG median relative terminal branch lengths on the unstacked side, while one comparison showed the opposite pattern (Figure 3Bi-Supplementary Data 4). The median difference across all seven contrasts was ΔR = +0.245. The single negative comparison occurred within the ciliates, where the stacked side showed a higher relative COG terminal branch length than the unstacked side. An exact one-sided sign test produced *p* = 0.0625, with six of seven contrasts occurring in the predicted direction. A one-sided Wilcoxon signed-rank test also did not reach the conventional threshold for statistical significance (*V* = 21, *p* = 0.1484). Although six of the seven comparisons followed the predicted direction, neither statistical test reached significance in the original analysis. The sister-clade analysis was repeated post-hoc without the ciliate comparison. All six remaining comparisons showed higher relative COG terminal branch lengths in unstacked lineages, with a median difference of ΔR = +0.296 (Figure 3Bii). Both the exact one-sided sign test (p = 0.0156) and Wilcoxon signed-rank test (p = 0.016) reached statistical significance in this reduced dataset. These results suggest that the predicted relationship was consistent across the six non-ciliate comparisons, while the opposing ciliate result substantially influenced the original analysis.

**Figure 3:**
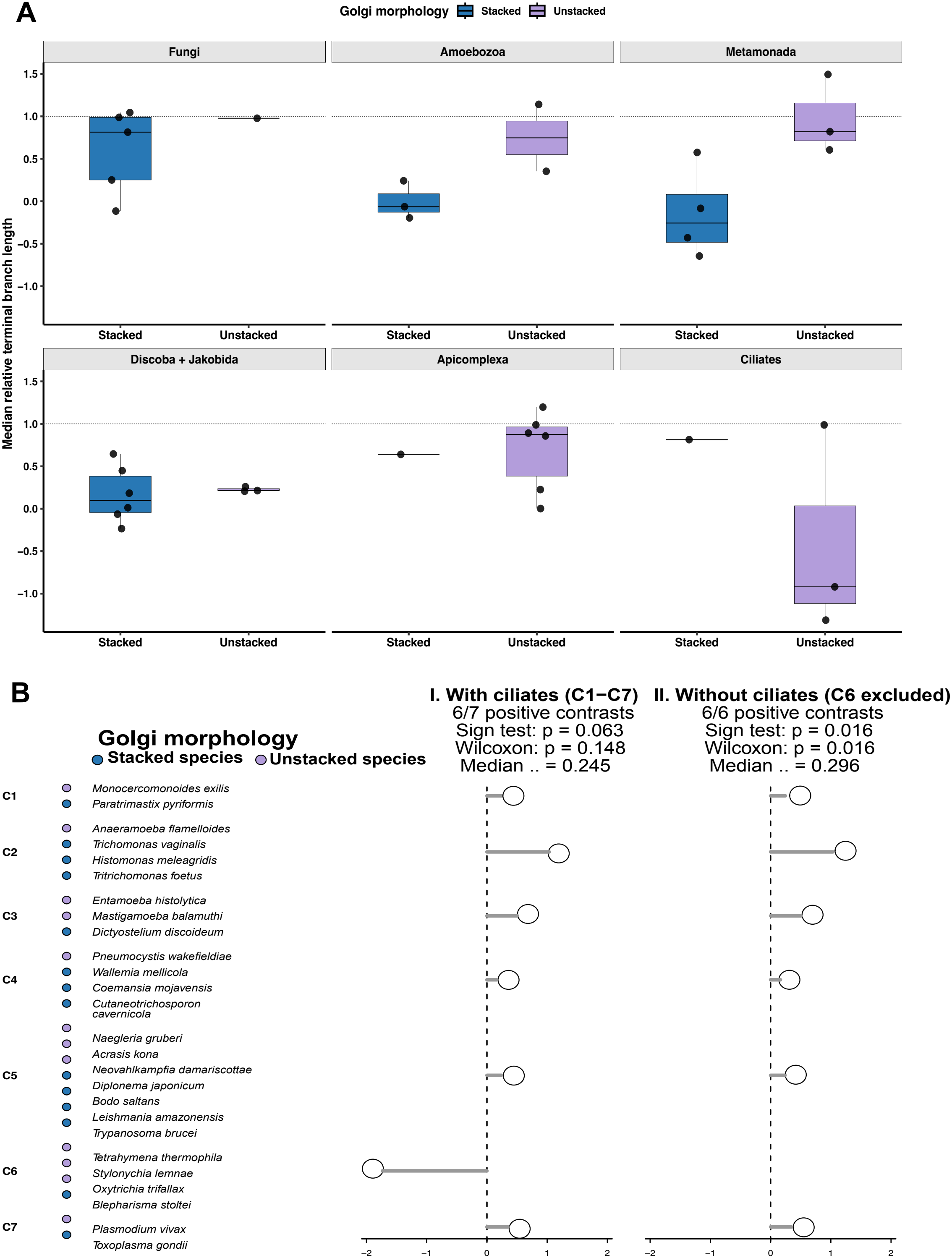
Statistical analyses support increased sequence divergence of COG proteins in lineage-focused comparisons of taxa with stacked versus unstacked Golgi morphology. A) Median evolutionary rates (assessed by proxy of median terminal branch length) within lineages. B) Topology defined sister clade contrasts, with one-sided sign test showing a trend for elevated value in taxa with non-canonical Golgi morphology but failing statistical significance when all seven comparisons are considered (i). However, when excluding the ciliates in a post-hoc analysis, the other six lineages (ii) do reach statistical significance.

As an orthogonal approach, in order to mitigate phylogenetic grouping, we examined the divergence of COG orthologues across all taxa examined grouping them into taxa with stacks vs unstacked morphologies. Stacked taxa had a median relative COG terminal branch length of - 0.062, compared with 0.712 in unstacked taxa (Figure 4A). A Wilcoxon rank-sum test (Supplementary Data 5) identified a significant difference between the two groups (*W* = 264, *p* = 0.0016), with unstacked Golgi species generally showing higher median relative terminal branch lengths among the COG proteins that remained. The relationship between total COG retention and relative terminal branch length (Supplementary Data 6) was also examined across 78 species represented in the phylogenetic dataset (Figure 4B). Spearman’s rank correlation revealed a significant negative relationship between total COG count and median relative COG terminal branch length (ρ = −0.381, *p* = 0.00069).

**Figure 4:**
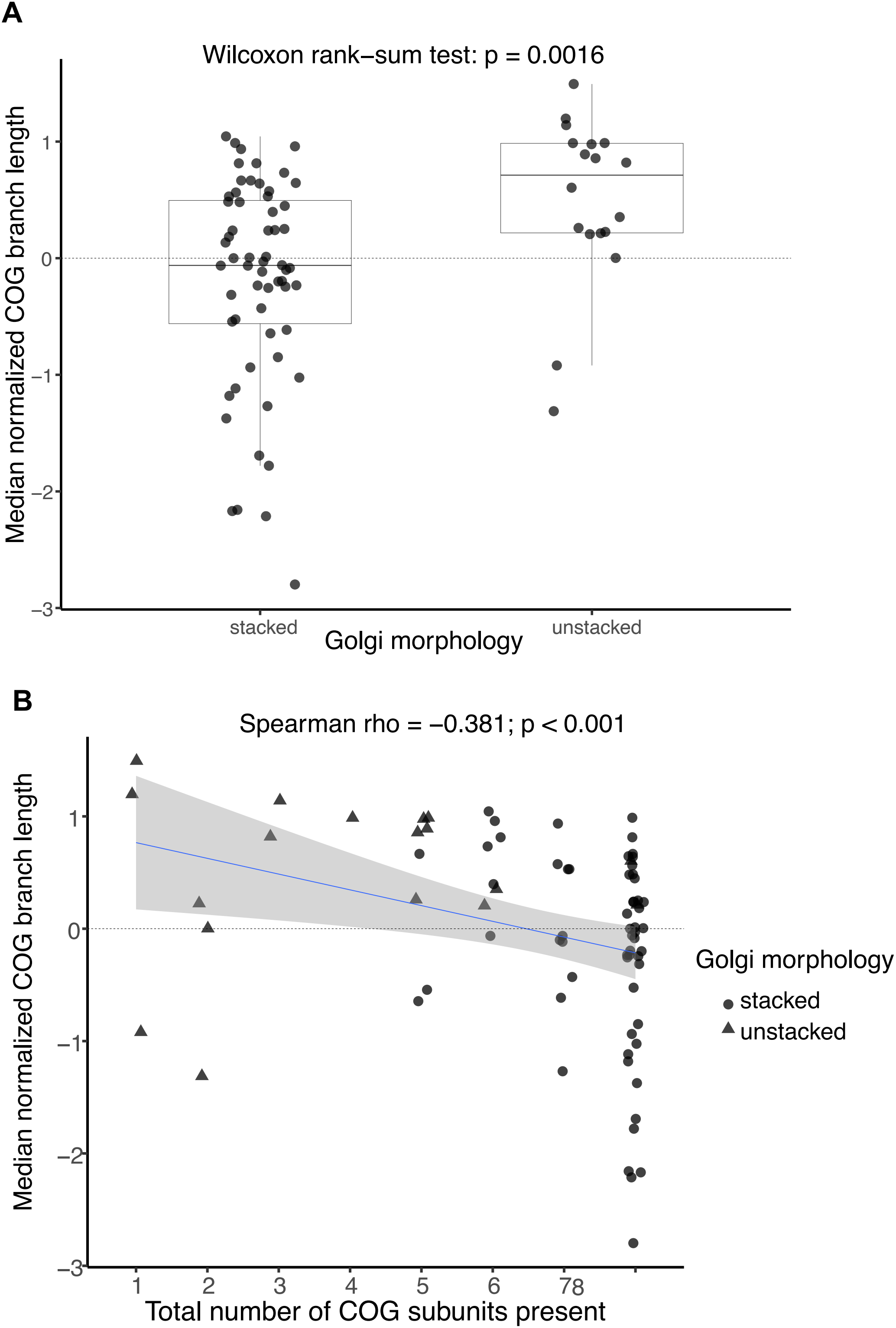
Statistical analyses support increased sequence divergence of COG proteins comparing taxa with stacked versus unstacked Golgi morphology across the span of eukaryotic diversity. A) COG evolutionary rate (assessed by proxy of median terminal branch length) by Golgi morphology showing statistically significant elevated value in taxa with non-canonical Golgi morphology by the Wilcox-ranked sum test. B) COG−complex complement and relative evolutionary rate showing significant correlation by the Spearman test.

## Discussion

In this study we comprehensively tested prior observations of reduced COG complement in organisms with unstacked Golgi. We found statistical significance to support this phenomenon by thorough assessment of the COG subunit complement in over 100 eukaryotic ‘omics datasets. We furthermore tested the conjecture that the lack of identified COG subunits was the result of a reduced selective constraint on COG proteins,. If true, then this would result in a higher evolutionary rate, which could be reflected in increased terminal branch length for those proteins in phylogenetic trees. We found that the COG proteins retained in the genomes of unstacked-Golgi taxa did show statistically higher branch lengths than those in stacked taxa overall and in most of the independent stacked/unstacked sister-clade comparisons.

There are limitations to the analysis worth acknowledging from the onset. Firstly, the study relied upon a set of publicly available ‘omics resources designed for broad sampling across the eukaryotic tree, but with quality and completeness differing substantially among taxa. False negatives in any given orthologue search are possible. We attribute the mean score of 6.79 COG subunits per genome in taxa with stacked Golgi bodies to this phenomenon. Our iterative approach using clade-specific BLAST, and HMM, is intended to mitigate this problem, as is the fact that we do not make strong inferences on failure to identify COG subunits in individual taxa but rather trends in aggregate. Secondly, Golgi morphology was subjectively coded as stacked or unstacked, based on literature available. Direct ultrastructural evidence was not equally available for every species, and the quality of published microscopy varied among taxa. Some classifications relied on evidence from closely related organisms or on Golgi structures that do not fit into the binary stacked/unstacked classification. The unusual Golgi organization found in ciliates illustrates this problem particularly well. A binary phenotype was needed for the comparative analysis portion, but it simplifies the true diversity of Golgi morphology across eukaryotes. Finally, and most obviously, the relative-rate normalization used here accounts for the different baseline divergence of between COG1-8 subunits. However, observed divergence in any given sequence could be due to increase in evolutionary rate in that taxon across its entire genome and a lineage with generally rapid protein evolution could also show relatively long COG branches for reasons unrelated specifically to COG function. For this reason, and to mitigate this effect, we did not make claims about individual taxa but rather based inferences on either multiple independent sets of taxa within lineages or averaged global divergences of proteins from taxa with stacked versus unstacked Golgi bodies. With those caveats in mind, there are still robust findings to consider.

While the data broadly supports a correlation between COG retention and Golgi stacking, several notable exceptions were observed. Some taxa with stacked Golgi encoded few COG components. This was particularly the case for members of the Haptista and the CRuMs+Ancyromonad lineages, which we attribute as likely false negatives due to either low completeness or low expression in transcriptomic datasets. On the other hand, and more intriguingly, some taxa maintain complete or near-complete COG complexes despite the possession of an unstacked Golgi, with *Anaeramoeba ignava* and members of the Heterolobosea as prime examples. The COG complex has multiple functions in vesicle trafficking and protein processing (Sumya and Lupashin, 2026), and so lineages may retain COG components for important functions, even after changes in their Golgi morphology. Taxa with unstacked Golgi may be particularly informative for teasing apart COG protein functions from stacked architecture as orthogonal comparisons to opisthokont model systems. The heterolobosean *Naegleria gruberi* encodes six of eight COG proteins and is being developed as a model system, making it a promising avenue for this approach (Kazana, von der Haar and Tsaousis, 2019).

The other standout counter example is the increased median relative terminal branch lengths observed in ciliates with stacked Golgi compared to those with non-canonical Golgi. Ciliate Golgi organization differs considerably within the phylum and from the classical eukaryotic configuration. For example, *T. thermophila* contains numerous small Golgi dictyosomes composed of only one or two cisternae (Kurz and Tiedtke, 1993), while ultrastructural studies of other ciliates, including *Stylonychia*, have described dispersed dictyosomes containing only a few flattened saccules (Esteve, 1972). While assigned as binary stacked vs unstacked, at least some ciliates likely occupy a morphological grey area between conventional stacked and unstacked Golgi. That statistical significance was reached, with both the sign test (p = 0.0156) and Wilcoxon signed-rank test (p = 0.016), in the six remaining sister-taxon comparisons after removal of ciliates from consideration suggests both that the relationship between Golgi morphology and COG sequence divergence is consistent across the non-ciliate lineages examined and that the opposing ciliate result may reflect differences in their Golgi organization or the functional requirements of their COG machinery. The small number of independent comparisons also remains a limitation to this analysis and a more in depth analysis of ciliate would be exciting in the future, particularly when combined with molecular cell biological studies.

Nonetheless, the data in total demonstrates that the COG complex appears to be evolutionarily linked with Golgi morphology throughout eukaryotic diversity. A reasonable interpretation is that the transition to an unstacked Golgi morphology may reduce the selective pressure required to maintain a complete COG complex, potentially highlighting an evolutionary link between Golgi architecture and the retention of a vesicle recycling system, as this is a major role played by the COG complex. Under this model, both subunit loss and increased sequence divergence could arise as parallel consequences of this altered functional demand on vesicle recycling more broadly or on other functions served by the stacked Golgi body architecture. These serve as a focused hypotheses for future investigations into other membrane-trafficking protein machinery. Testing these possibilities is an exciting direction for evolutionary cell biology, now that our findings provide a clear indication that the loss of canonical Golgi body morphology can leave a footprint on the membrane-trafficking machinery, as evolutionary reduction has done for other organelles.

## Materials and Methods

### Taxon Sampling

Species were selected to maximize phylogenetic representation across eukaryotic supergroups with both stacked and unstacked Golgi morphologies represented across the dataset where available. Taxa sampled by Barlow et al. (Barlow *et al*., 2018) provided a starting framework because it included broad sampling of eukaryotes with both canonical and non-canonical Golgi morphologies. Each clade was then expanded based on the availability of genomic and ultrastructural data. The broad phylogenetic framework described by Adl et al. (Adl *et al*., 2019) was used as a basis for organizing eukaryotic relationships, with additional lineage-specific phylogenetic information incorporated during construction of the backbone species topology (Williamson *et al*., 2025; Zlatogursky *et al*., 2025; Valt *et al*., 2026).

Previously published COG complex annotations were incorporated from existing studies (Santana-Molina, Gutierrez and Devos, 2021; Richardson and Dacks, 2022; Marsilia *et al*., 2023; Novák *et al*., 2023), These studies provided comparison points for the homology searches and additional phylogenetic coverage. Golgi morphology was classified as stacked or unstacked based primarily on published ultrastructural and cell-biological literature. Where direct species-specific ultrastructural information was limited, classification was based on the strongest available evidence, including closely related taxa where appropriate. The final morphology assignments and COG subunit counts used for statistical analysis are provided in Supplementary Data 2.

### Bioinformatics and Initial COG Homology Detection

BLAST searches against ‘omics datasets from NCBI, JGI/PhycoCosm, FigShare, and other publicly available sequence databases were used for initial COG homology detection. While individual web-based BLAST analyses were performed against NCBI and JGI databases for supplementary searches, the majority of the following analyses were conducted using the AMOEBAE (Barlow *et al*., 2023) workflow. COG1-COG8 protein sequences from *Homo sapiens* were used as the primary query set as all eight subunits are functional well-characterized. Candidate homologues were initially screened using an E-value threshold of ≤0.05 in forward searches and by retrieval of the query sequence by Reciprocal Best Hit Criteria also by an E-value of ≤0.05.

To improve the accuracy of the initial COG annotations, additional validation steps were performed following the primary BLAST-based analysis. To reduce potential bias arising from the use of *H. sapiens* as the primary query species, Forward and reverse BLAST searches were conducted using COG sequences from phylogenetically closer taxa within each major clade where suitable query species were available. To increase sensitivity for divergent homologues, profile-based searches were also performed. Confirmed protein sequences for each COG subunit were aligned using MAFFT version 7.526 (Katoh and Standley, 2013), and the resulting multiple sequence alignments were used to construct profile HMMs. These profiles were then applied to taxa where individual COG subunits had not been detected in the previous BLAST analyses. Finally, the UniProt database was queried for each of the organisms in the taxon set with the keyword “COG” using an R-script. Retrieved proteins were then used as queries via manual BLAST searches on the NCBI website against *H. sapiens* or the database of the most closely related organism to the taxon of interest with a validated orthologue of the protein in question. Proteins convincingly retrieving known *H. sapiens* orthologues or proteins from related taxa previously validated as COG orthologues from the above steps were considered positive hits.

Evidence from the initial searches, clade-specific searches, HMM analyses, accession verification, and supported published annotations was integrated to produce the final COG presence/absence dataset (Supplementary Data 2). Accession numbers of positive orthologues are provided in Supplementary Data 2. Notably, COG homologues represented only by nucleotide or partial-sequence evidence were retained in the biological presence/absence dataset where supported, but were not suitable for the subsequent protein phylogenetic analyses. Due to this criterion the number of COG proteins represented in the phylogenetic analysis of a species may be smaller than its manually created total COG count.

### Phylogenetic analysis

For the terminal branch-length analyses, COG1-8 were treated as separate protein datasets. Using only complete protein sequences, orthologues for each COG subunit were aligned independently using MAFFT version 7.526 (Katoh and Standley, 2013) using the EINSI strategy. Poorly aligned and gap-rich regions were removed using trimAl(Capella-Gutiérrez, Silla-Martínez and Gabaldón, 2009) v1.4.rev22 using the gappyout parameter. Alignments are deposited in Figshare: https://doi.org/10.6084/m9.figshare.35224147

Phylogenetic analyses were performed using IQ-TREE (Wong *et al*., 2026). ModelFinder (-m MFP) (Kalyaanamoorthy *et al*., 2017) was used to select the amino-acid substitution model, and branch support was assessed using 1000 ultrafast bootstrap replicates (-bb 1000). A manually curated backbone eukaryote tree of species analyzed by the initial genomic study was constructed to provide a reference topology for the phylogenetic analyses Supplementary Figure 2. The backbone tree was used to guide topology only, numerical branch lengths associated with the backbone tree were not used in the study’s evolutionary-rate calculations. A separate constraint tree was generated for each COG alignment (Supplementary Figure 2), whereby species represented by usable protein sequences in the protein alignments were identified and matched to their positions in the backbone species topology. All taxa absent from the COG alignment were then pruned from a copy of the backbone tree while preserving the relationship amongst the retained taxa.

For branch length estimations, each COG-specific protein alignment was analysed using its corresponding constraint tree, using “-g” option. The general common structure was: iqtree2 -s COGX_alignment.afa -g COGXconstraint.treefile -m MFP -bb 1000. The constraint trees fixed the accepted species-level relationships while allowing IQ-TREE to optimize the model parameters and branch lengths for each COG subunit as above (Supplementary Figures 3-constrained tree). The resulting terminal branch lengths represent the estimated number of amino-acid substitutions per site along each terminal branch. Although these measurements reflect accumulated sequence divergence rather than evolutionary rates directly, they were used as a proxy value to investigate differences in COG divergence among species with stacked and unstacked Golgi morphologies.

### Statistical Analysis

All statistical analyses were performed using the R version 4.2.2 and ape Version 5.8 packages. In all cases, the relevant statistical test was chosen, and additional aesthetic aspects of the figure defined. OpenAI was then only used to write the relevant script to run R. For each analysis, the raw data used (<filenameoffigurepanel>_rawdata.csv), the script used and relevant session output_including statistical methods (<filenameoffigurepanel>_script_session.txt) and (<filenameoffigurepanel>_Statistical_Results are provided (Supplementary data 3-6). Final values for statistical analyses were confirmed manually and the authors take all responsibility for the final results. All Supplementary Data for statistical analysis are deposited at https://doi.org/10.6084/m9.figshare.35224147.

Terminal branch lengths were extracted from the final IQ-TREE treefile for each COG protein phylogeny. For each species, the tree edge terminating at the corresponding top was identified and its edge length value extracted. Terminal branch length was defined as the branch extending from the species tip to its immediate ancestral node, and not as the complete root-to-tip evolutionary distance. The resulting dataset was checked for duplicate species + COG observations, missing branch lengths, and zero or negative branch-length values prior to analysis. Species names and COG identifiers were also checked for consistency between the phylogenetic and biological datasets.

Raw terminal branch lengths were not directly pooled across COG1-8 because the eight proteins differed in their baseline levels of sequence divergence. To mitigate for relative evolutionary rate of the protein overall, each species +COG terminal branch length was normalized relative to the median branch length of that COG with the formula

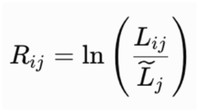

where, i represents a species and j represents a COG protein. L_ij_ is the terminal branch length for species i and COG j, while tilde L_j_ is the median terminal branch length across all species represented for COG j, regardless of Golgi morphology. R_ij_ is the resulting normalized terminal branch length.

The natural logarithm transforms a branch-length ratio of one to zero, placing the median normalized value for each COG at zero while retaining the proportional differences among branches. A normalized value of zero represents a terminal branch equal to the median for that COG, positive values represent relatively longer branches and negative values represent relatively shorter branches. The median was selected as the reference because the raw COG branch-length distributions were right-skewed and included relatively long branches. Species were represented by between one and eight usable COG protein branch lengths. To obtain a single species-level measure, the normalized branch lengths available for each species were summarized using their median. This median normalized COG branch length was used as the primary species-level relative COG terminal branch length measurement because it reduced the influence of any individually long COG branches (Supplementary Figure 4).

The final manually curated COG presence dataset was used to calculate the total COG count for each species. Total COG counts were compared between taxa with stacked and unstacked Golgi using a two-sided Welch independent-samples *t*-test. Welch’s test was used to compare group means without assuming equal variances. All species included in the final comparative genomic dataset were retained for this analysis (70 stacked and 37 unstacked taxa). Statistical significance was set at α = 0.05. The association between total COG count and the species-level relative COG terminal branch length was tested using Spearman’s rank correlation. Total COG count was compared with the median normalized COG branch length for each species represented in the evolutionary-rate dataset. This analysis tested whether species retaining fewer COG subunits tended to differ in the evolutionary rates of their remaining COGs. Species-level median normalized COG branch lengths were compared between stacked and unstacked Golgi taxa using a two-sided Wilcoxon rank-sum test. The Welch’s t-test, Spearman correlation, and Wilcoxon rank-sum test were considered exploratory, as individual species are not phylogenetically independent observations. In addition, the within-COG normalization corrects for baseline branch-length differences among COG1-8 but does not remove lineage-wide differences in median normalized COG branch length.

To investigate whether the predicted relationship was consistent across independent evolutionary transitions, without relying on the numerical branch lengths of the backbone species tree, topology-defined stacked and unstacked sister-clade comparisons were identified from the manually curated species topology. Species without median normalized COG branch length data were first removed from the topology. Sister nodes were then identified in which one daughter clade contained only stacked-Golgi taxa and the other contained only unstacked-Golgi taxa. Each sister-clade pair was treated as one evolutionary comparison. Where a side contained multiple species, its relative COG terminal branch length was represented by the median of the species-level rates within that clade difference-in-relative-rate formula:

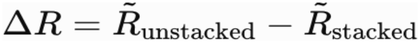

Positive values indicate a higher relative COG terminal branch length in the unstacked clade, and negative values indicate a higher rate in the stacked clade. The dataset consisted of seven contrasts that met these criteria.

Two complementary one-sided nonparametric tests were applied to the seven sister-clade contrasts. An exact sign test, done using binom.test() in R, tested whether the proportion of contrasts with Delta R > 0 exceeded the null expectation of 0.5. This test evaluates the consistency of the predicted direction without considering the magnitude of the effect. A one-sided Wilcoxon signed-rank test was also used to determine whether the paired sisterclade differences were shifted above zero while incorporating both the direction and magnitude of the contrasts. Each sister-clade comparison was treated as one unit of replication.

## Acknowledgements

We thank Drs. Sandra Alvarez-Carretero and Vladimir Lupashin for constructive comments on the manuscript and members of the Dacks lab for collegial support. M. A. was supported by an Undergraduate Student Research Award and work in the Dacks lab is supported by Discovery Grants both from the Natural Sciences and Engineering Research Council of Canada (RES0074561).

## Author Contributions

JBD conceived of the work. MA performed analyses. Both were involved in data analysis, interpretation, writing, and editing the manuscript.

## AI Usage Declaration

OpenAI was used to generate scripts for statistical analyses in R. All results were confirmed manually. The authors take responsibility for the data and conclusions.

## Supplementary Figure legends

**Supplementary Figure 1: Unconstrained phylogenies of COG subunits.** Phylogenies of COG subunits 1-8 show the general reconstruction of major eukaryotic groups, consistent with lack of clear horizontal gene transfer or contamination of genome projects for these proteins. Best IQTree topology, arbitrarily rooted is shown with Ultrafast bootstrap node support percentages. A) COG1. B) COG2. C) COG3. D) COG4. E) COG5. F) COG6. G) COG7. H) COG8.

**Supplementary Figure 2: Constrained tree topologies for COG subunits.** Topologies for each subunit based on the organismal relationships of the taxa encoding the specific orthologue are shown. A) COG1. B) COG2. C) COG3. D) COG4. E) COG5. F) COG6. G) COG7. H) COG8. I) The template relationships for all organisms in the full dataset used for phylogenetics based on (Williamson *et al*., 2025; Valt *et al*., 2026).

**Supplementary Figure 3: Constrained phylogenetic trees for each subunit.** The resulting phylogenetic trees constrained to the topologies for the respective subunits are provided. The terminal branch length values for downstream sequence divergence calculations and statistical tests are derived from these tree topologies. A) COG1. B) COG2. C) COG3. D) COG4. E) COG5. F) COG6. G) COG7. H) COG8.

**Supplementary Figure 4: Flow chart illustrating statistical tests for branch length divergence.** A) The generalized case for how the terminal branch lengths from individual trees are integrated into a single value for a given taxon. B) Example using *Monocercomonoides* sp. to better illustrate the process. Notably, in this figure as opposed to figures 1 and 2, the Coulson plot pies represent the COG subunits present in a given taxon, with each segment being a subunit COG 1-8.

## Supplementary data

**Supplementary Data 1: Accession numbers for all COG subunits in all taxa identified by our protocol.** Entries in red are reported in the literature, but failed our BH validation, are thus are not included in our accounts. The database where the relevant ‘omics dataset was drawn is given for each taxon.

**Supplementary Data 2: Tabulation of COG binary COG count and Golgi morphology by organism.** Organisms are listed by taxonomic rank (supergroup, genus, species). Golgi morphology is based on characterization by TEM and in a few cases based on assumption of the same character state as the closely related sister taxon. For each subunit, the count is either present (1) or absent (0) to enable downstream statistical analysis.

**Supplementary Data 3: Data package in support of statistical analysis shown in Figure 2B**. In this and subsequent data packages, the following are provided: the raw data on which the calculated, the Rscript used to run the calculation, the session info, the session output, and the results. Final numbers shown in the figure and cited in the text are given in the “Statistical_Results” file.

**Supplementary Data 4: Data package in support of statistical analysis shown in Figure 3B**. In this and subsequent data packages, the following are provided: the raw data on which the calculated, the Rscript used to run the calculation, the session info, the session output, and the results. Final numbers shown in the figure and cited in the text are given in the “Statistical_Results” file.

**Supplementary Data 5: Data package in support of statistical analysis shown in Figure 4A**. In this and subsequent data packages, the following are provided: the raw data on which the calculated, the Rscript used to run the calculation, the session info, the session output, and the results. Final numbers shown in the figure and cited in the text are given in the “Statistical_Results” file.

**Supplementary Data 6: Data package in support of statistical analysis shown in Figure 4B**. In this and subsequent data packages, the following are provided: the raw data on which the calculated, the Rscript used to run the calculation, the session info, the session output, and the results. Final numbers shown in the figure and cited in the text are given in the “Statistical_Results” file.

