## Supplementary Figure 1 for "Loss of Golgi stack morphology is reflected in COG complex evolution across eukaryotes"

### Supplementary Figure 1a (COG1)

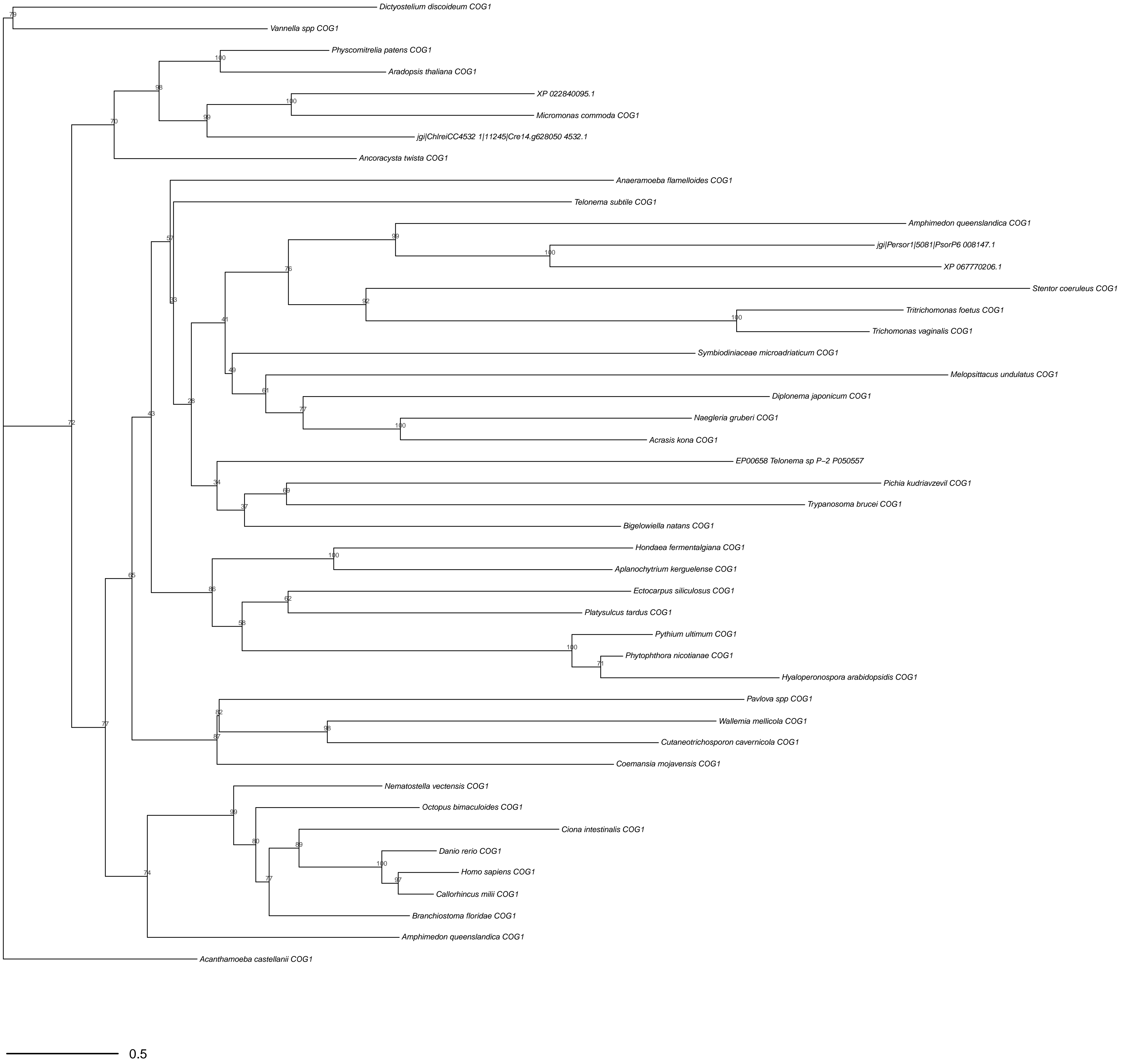

### Supplementary Figure 1b (COG2)

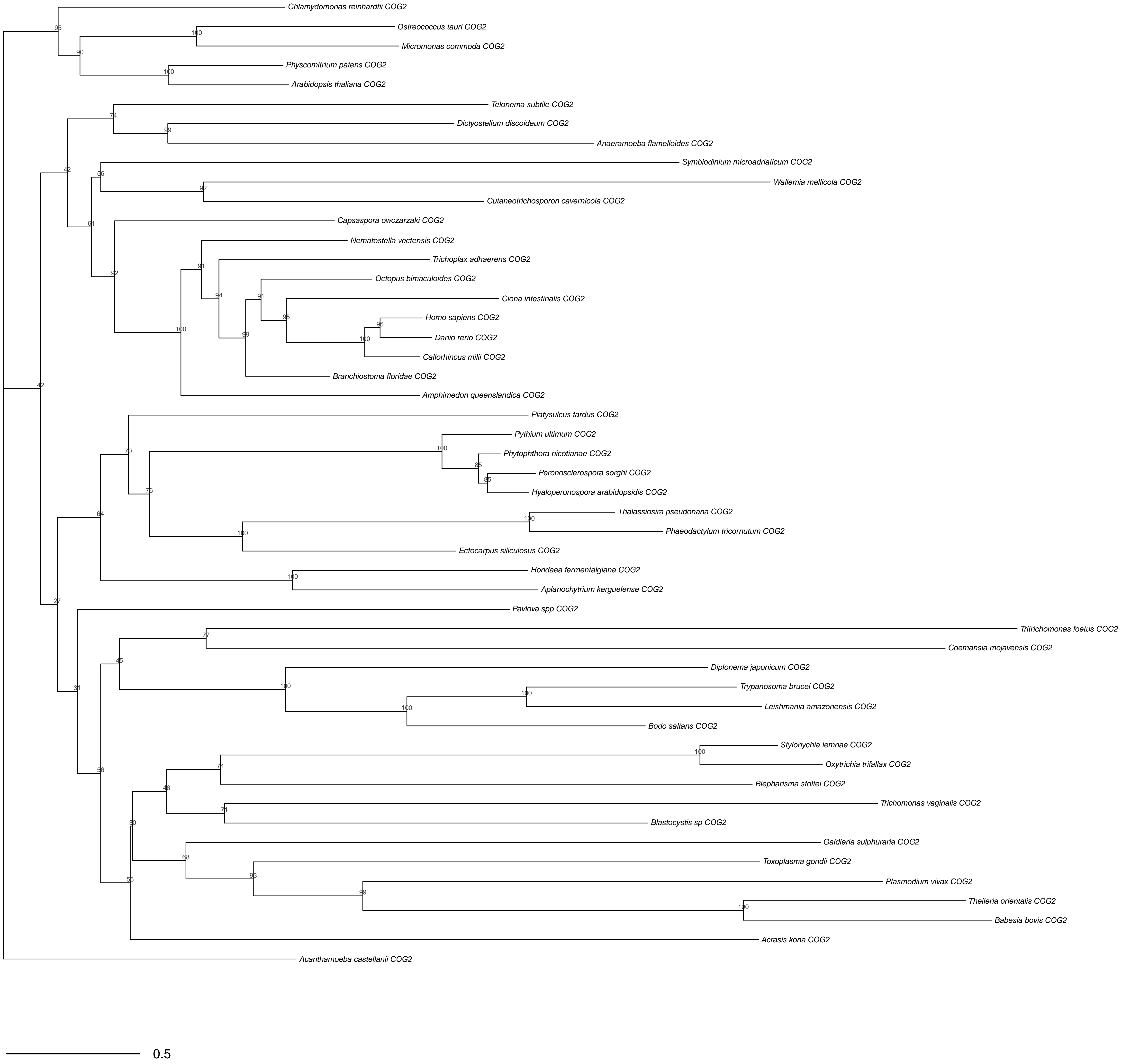

### Supplementary Figure 1c (COG3)

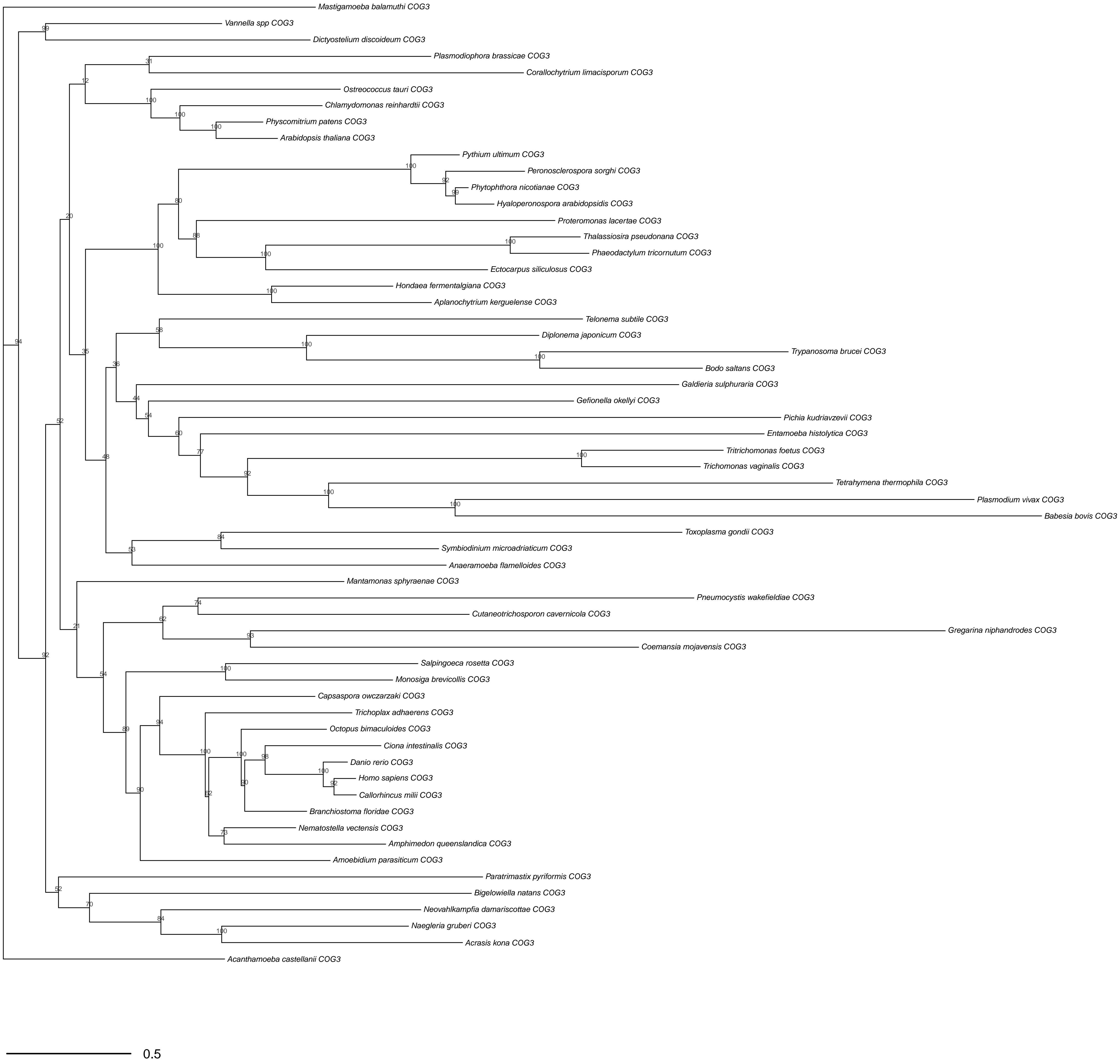

### Supplementary Figure 1d (COG4)

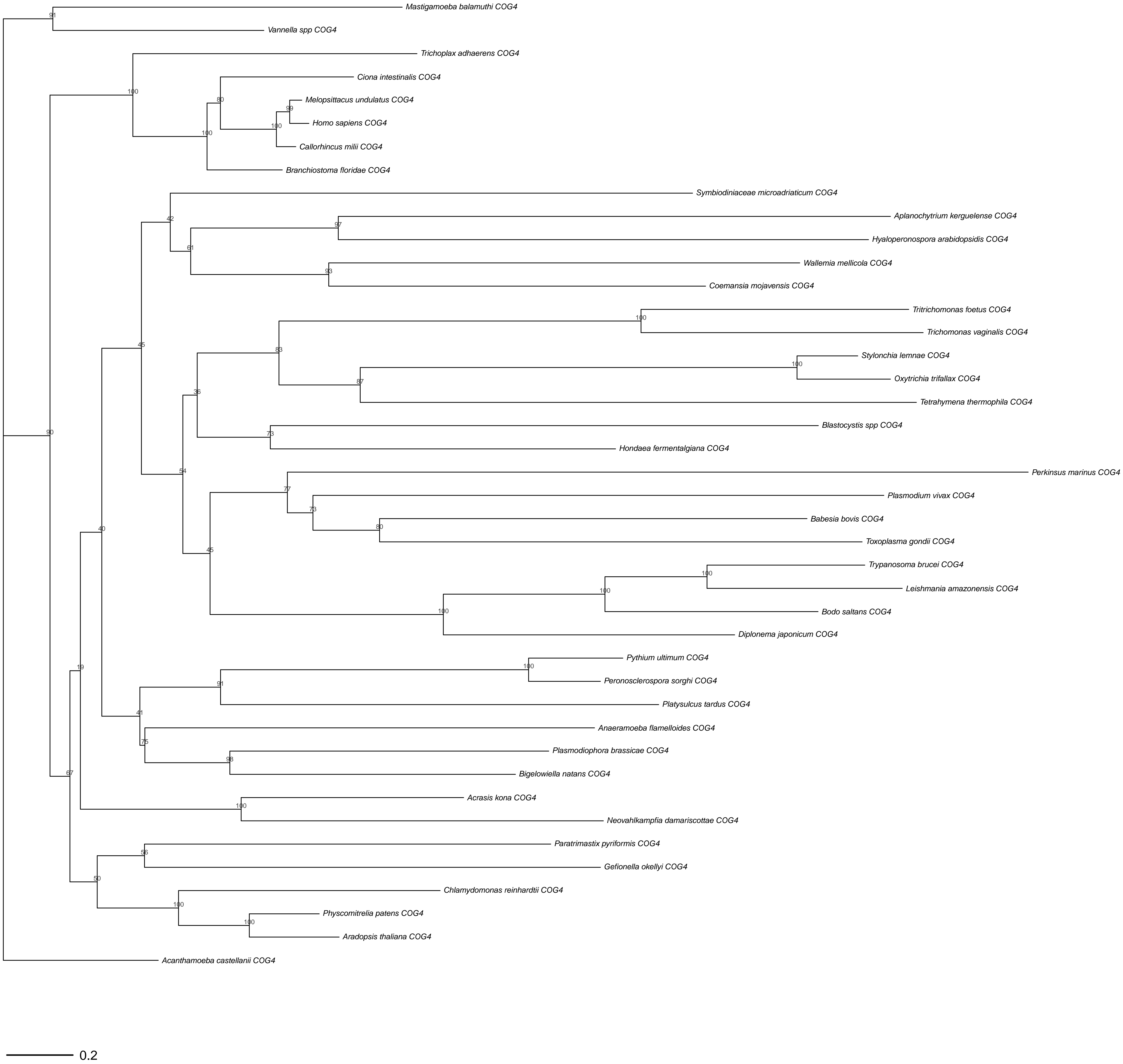

### Supplementary Figure 1e (COG5)

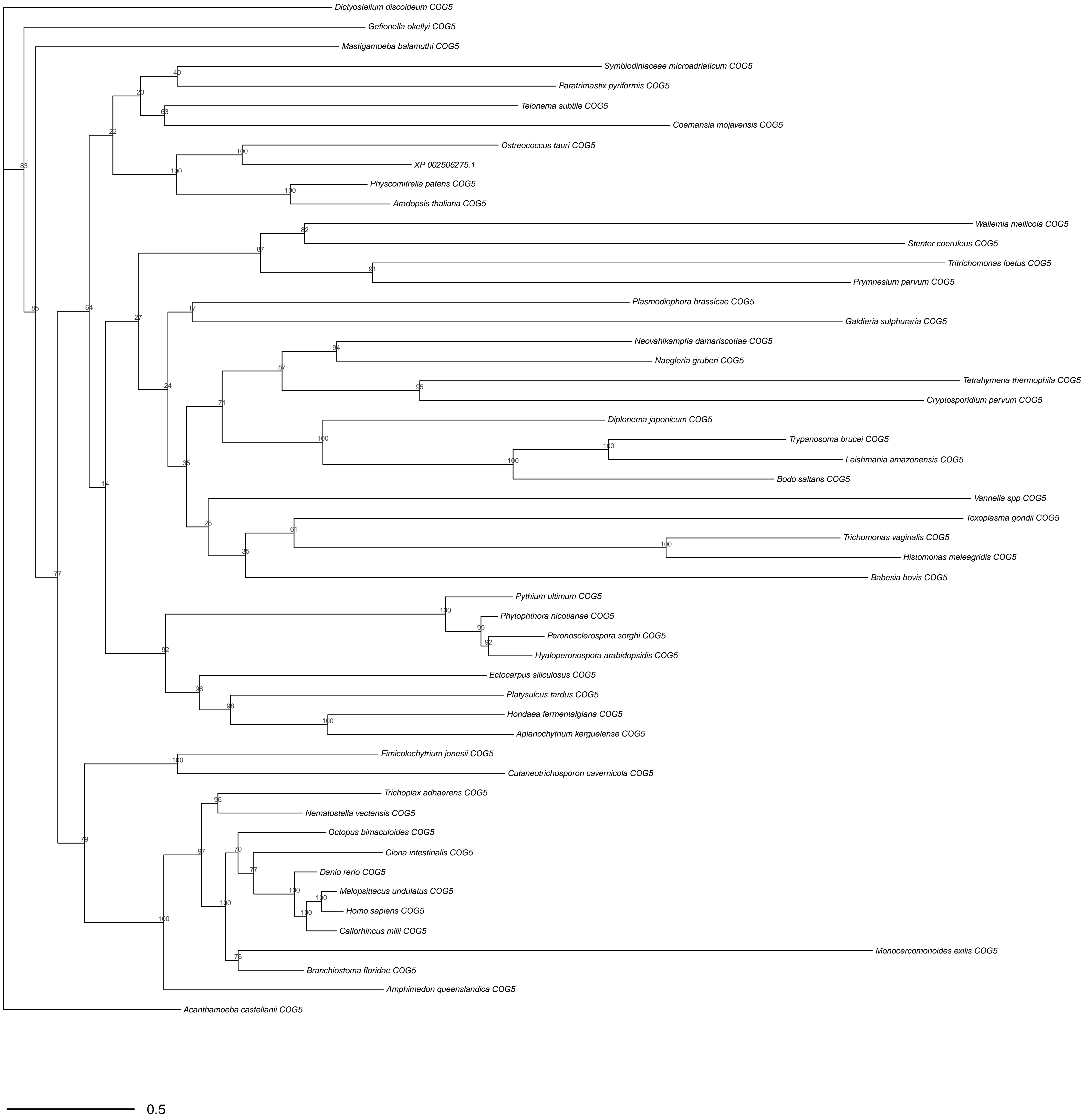

### Supplementary Figure 1f (COG6)

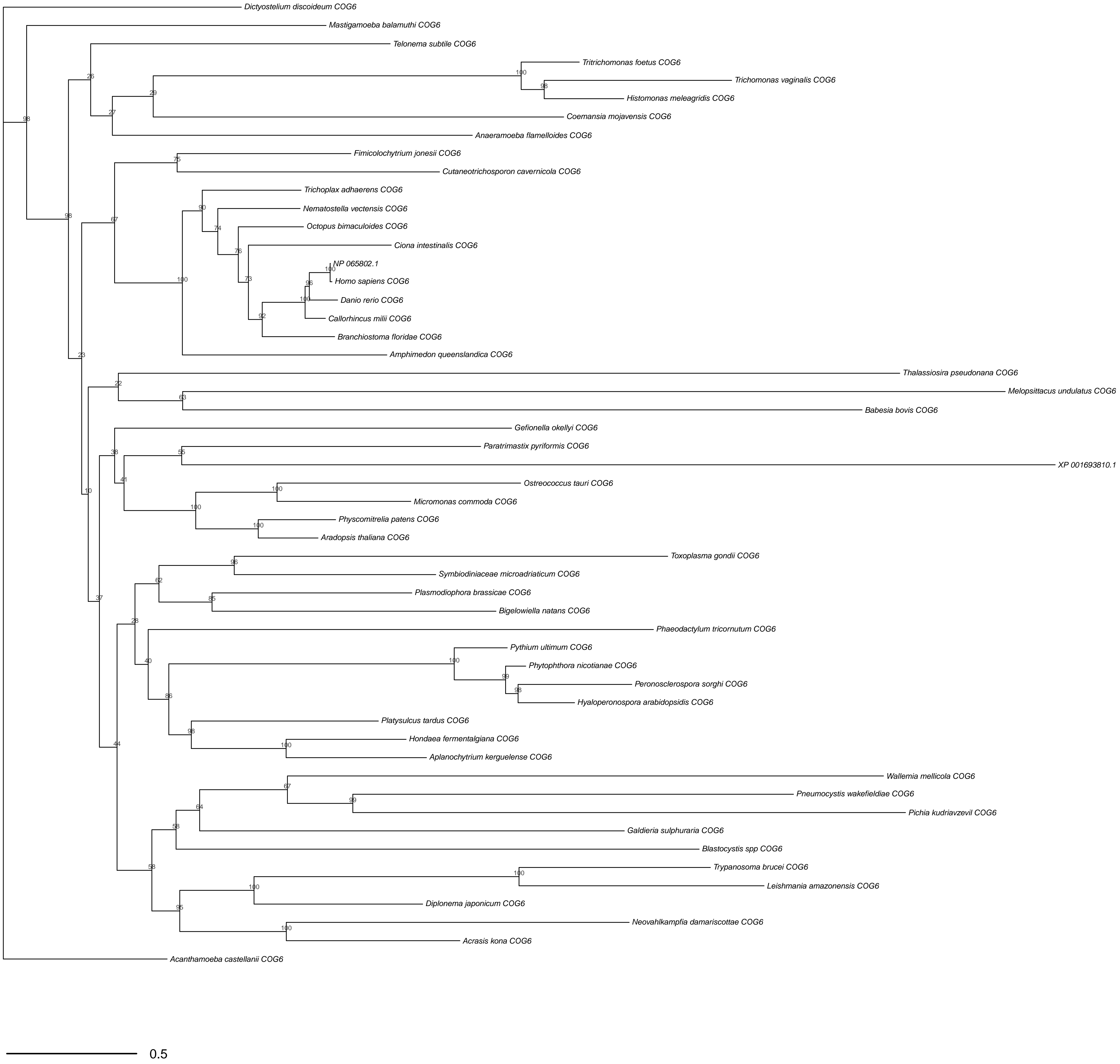

### Supplementary Figure 1g (COG7)

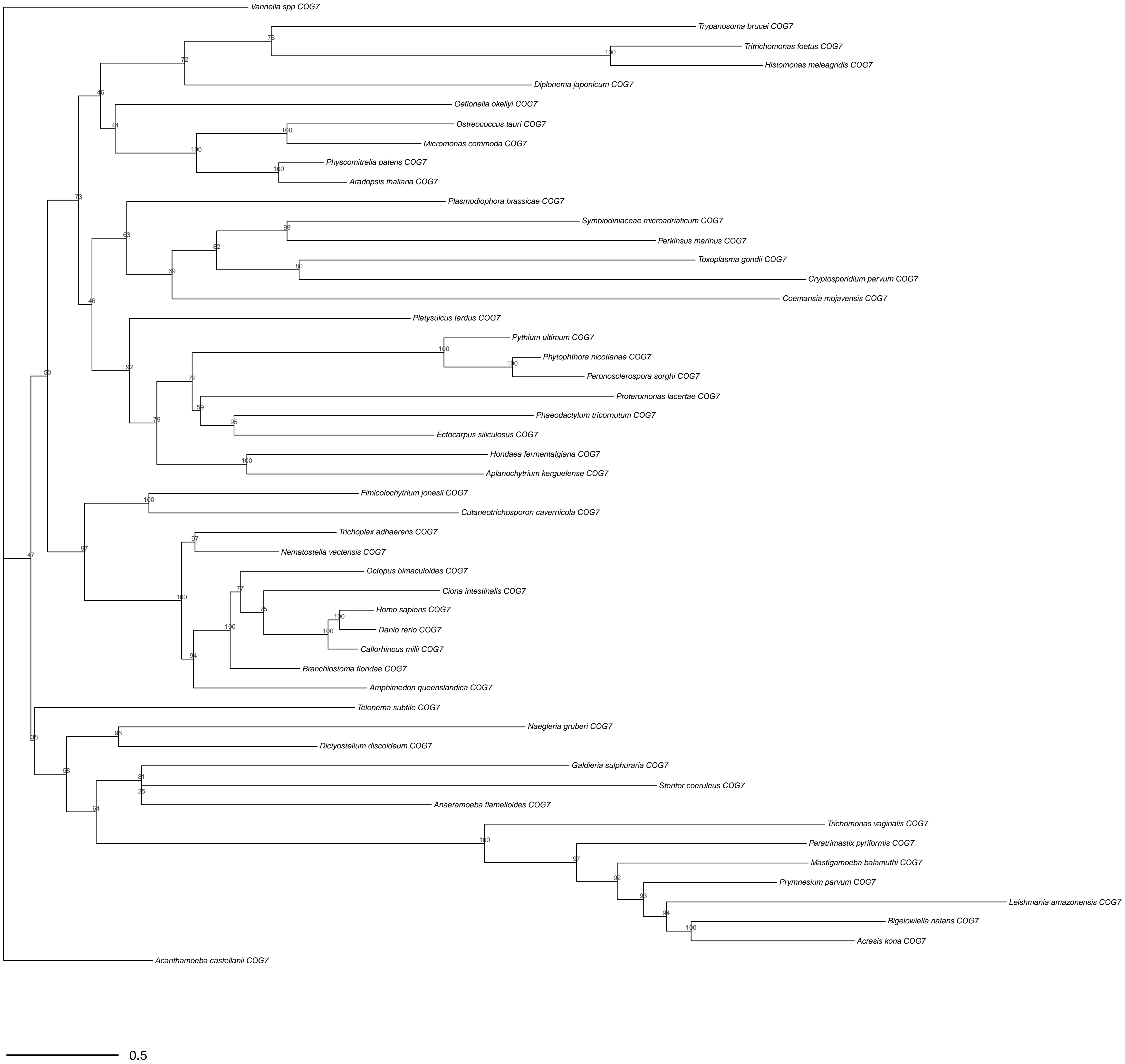

### Supplementary Figure 1h (COG8)

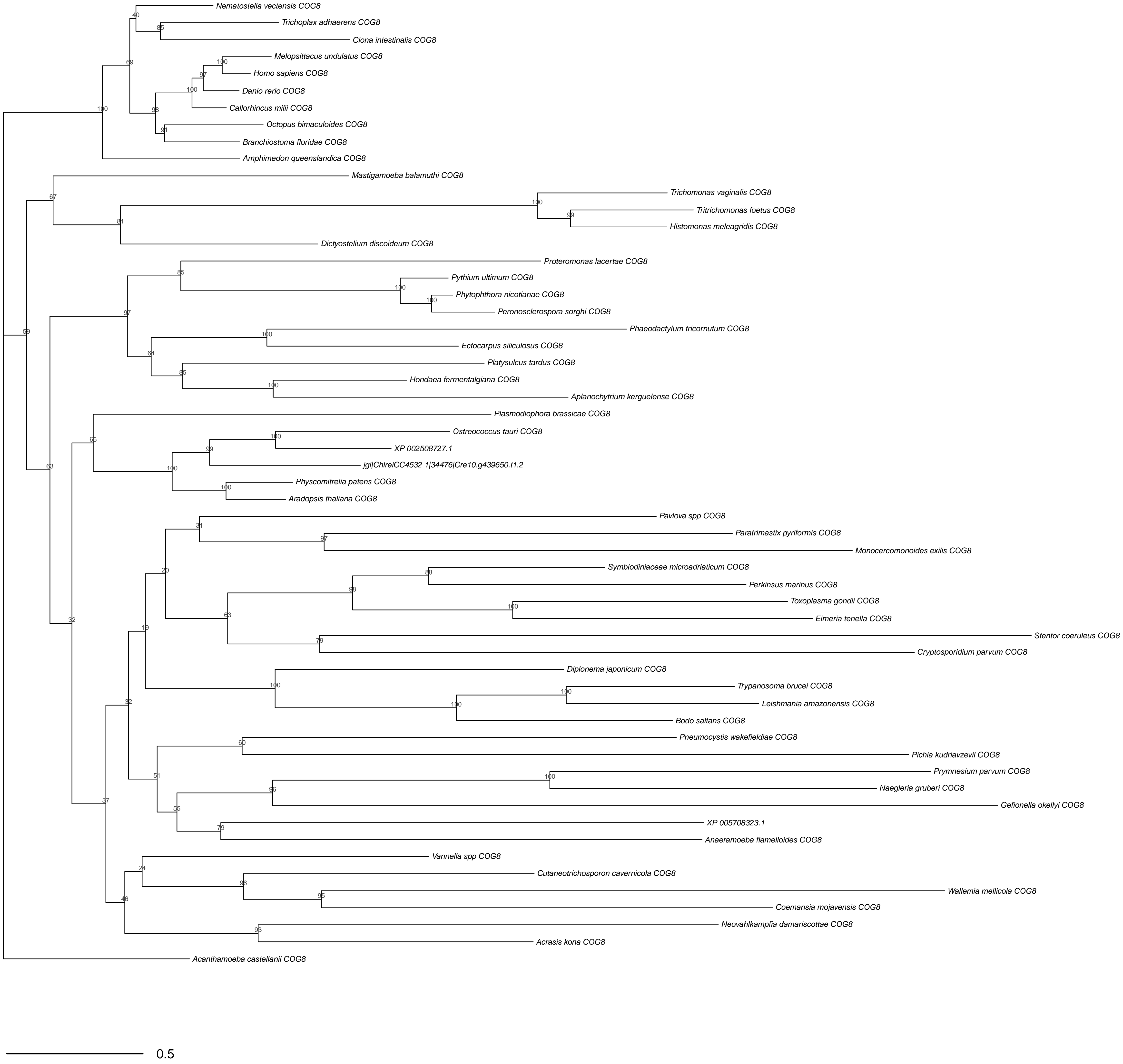
