## Supplementary Figure 2 for "Loss of Golgi stack morphology is reflected in COG complex evolution across eukaryotes"

### Supplementary Figure 2a (COG1)

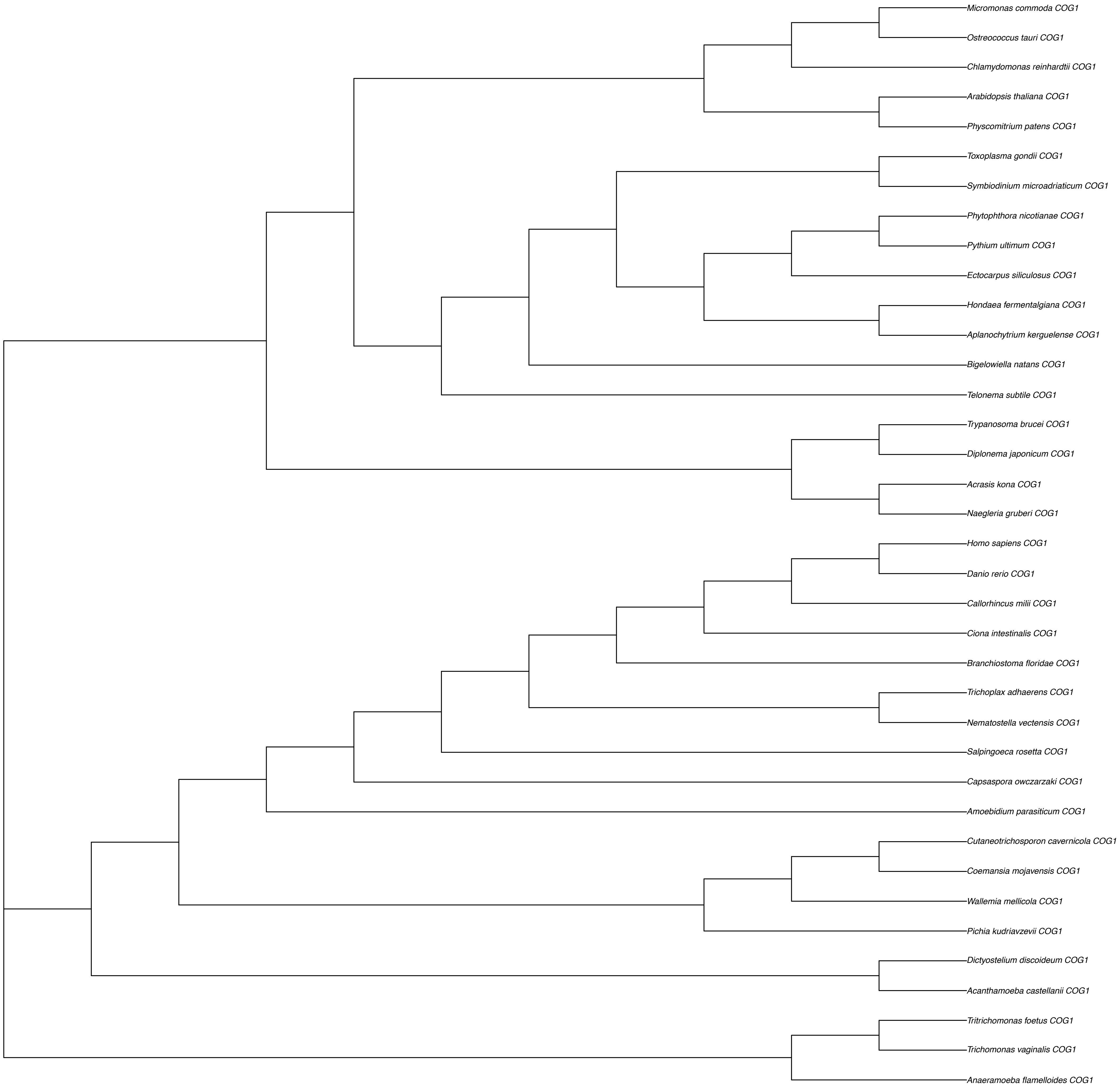

### Supplementary Figure 2b (COG2)

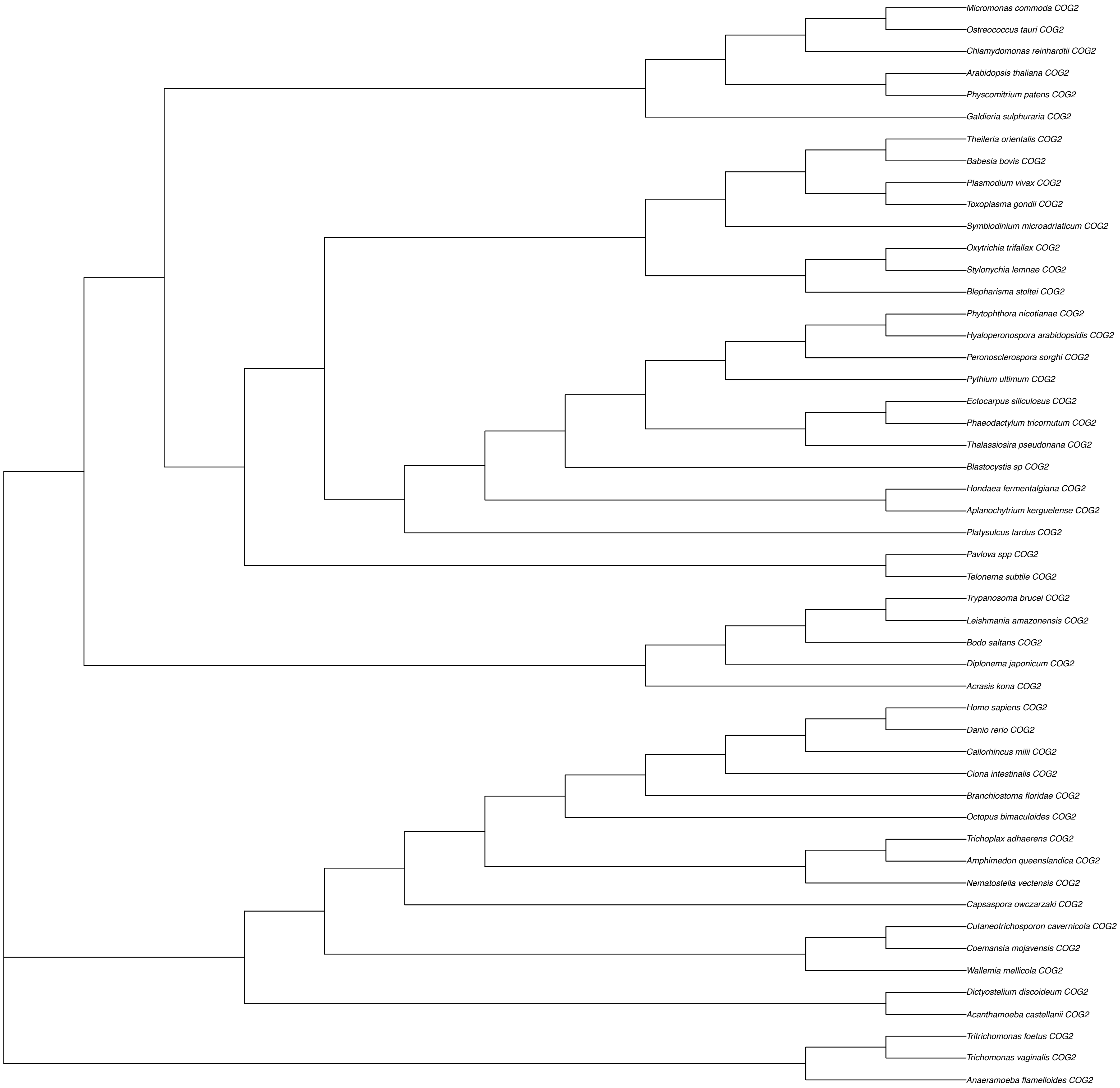

### Supplementary Figure 2c (COG3)

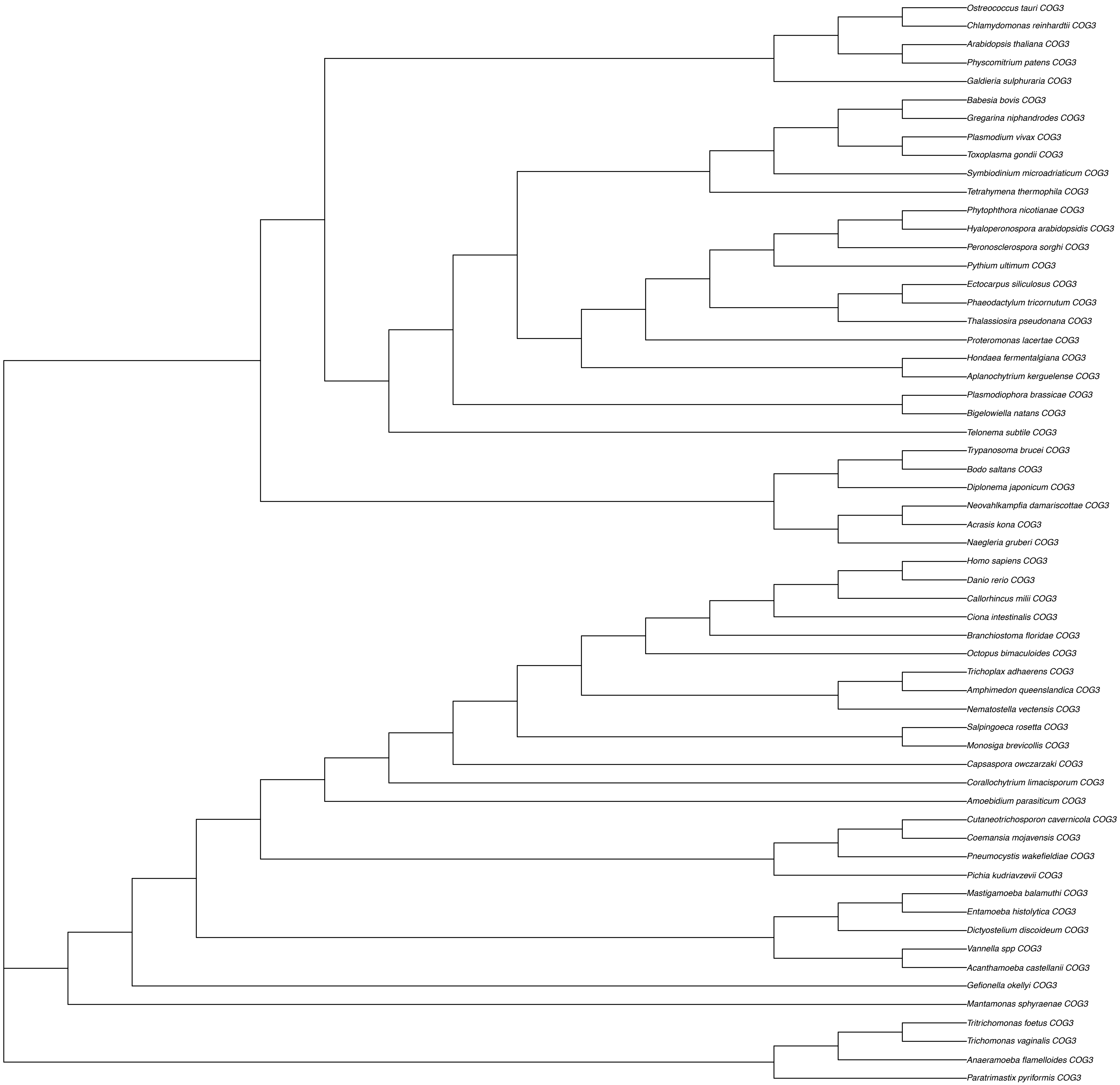

### Supplementary Figure 2d (COG4)

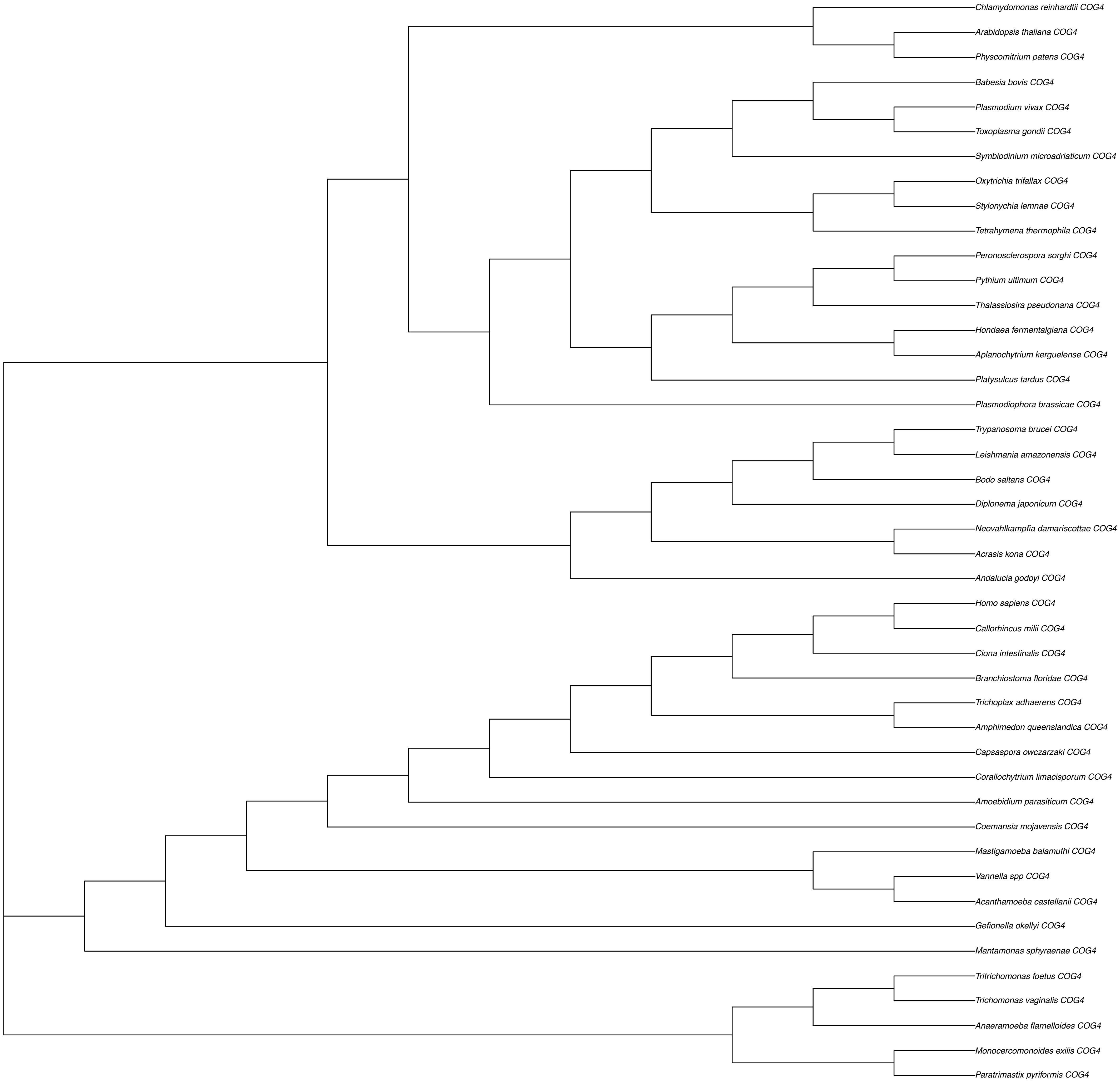

### Supplementary Figure 2e (COG5)

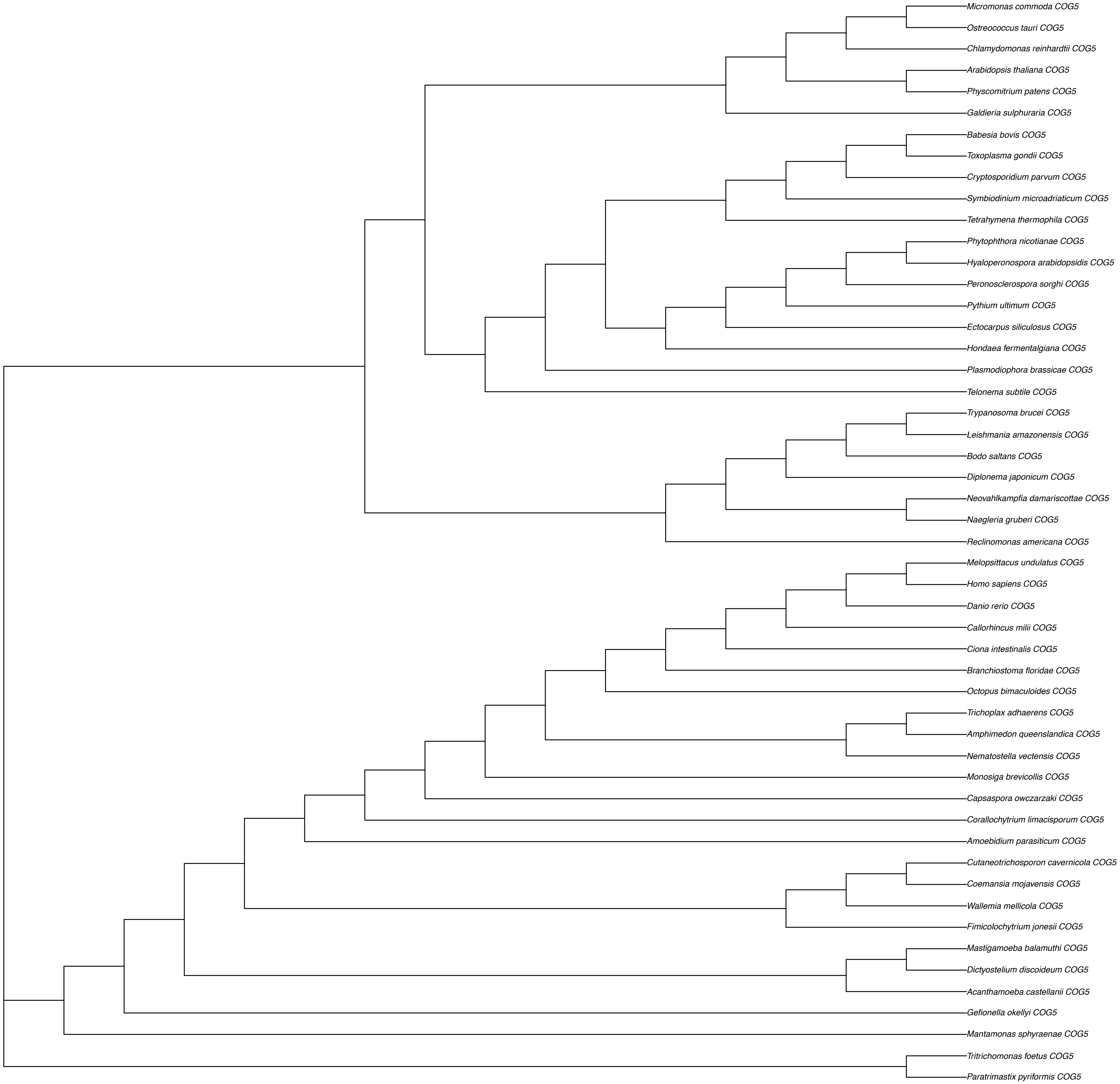

### Supplementary Figure 2f (COG6)

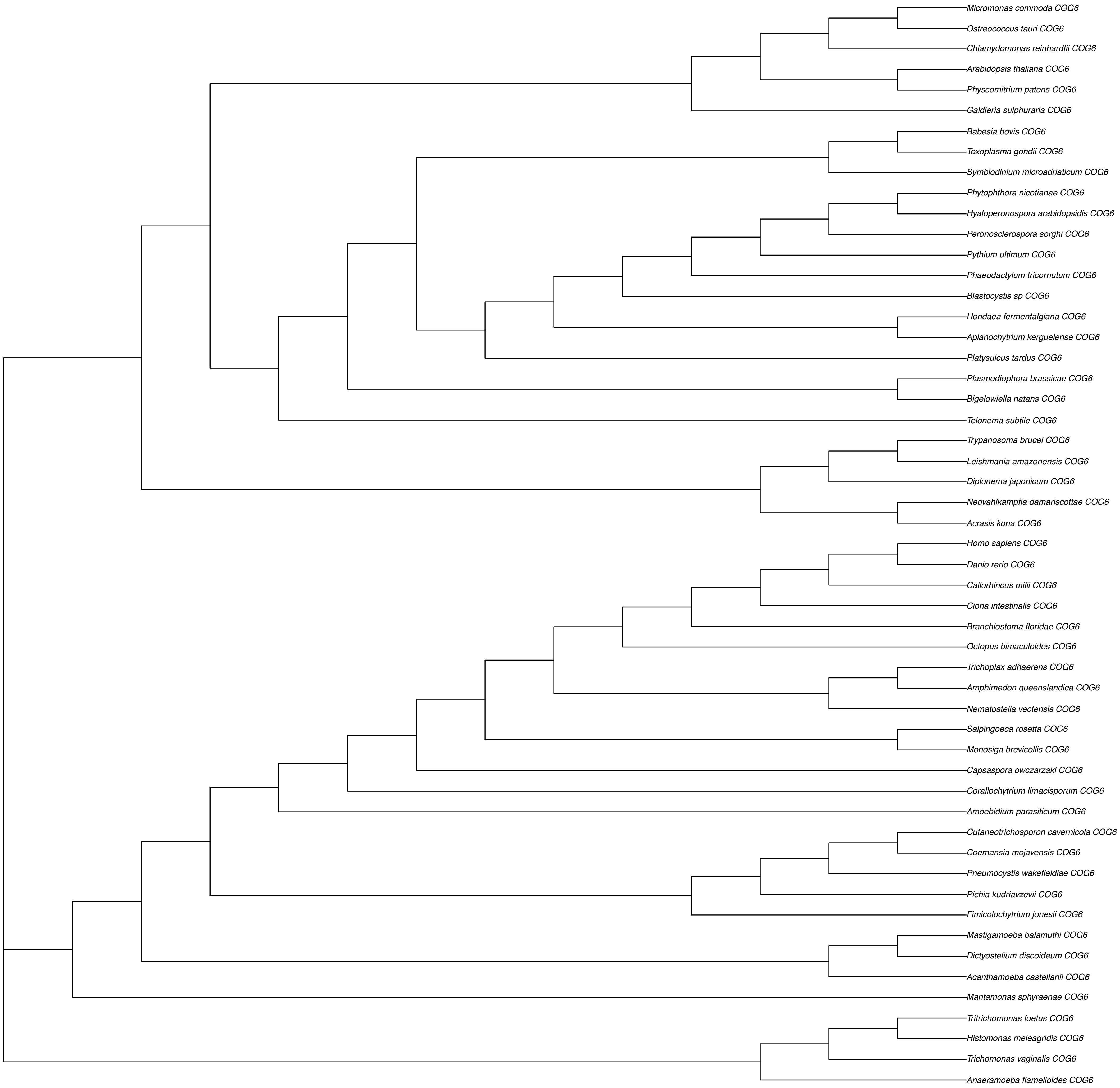

### Supplementary Figure 2g (COG7)

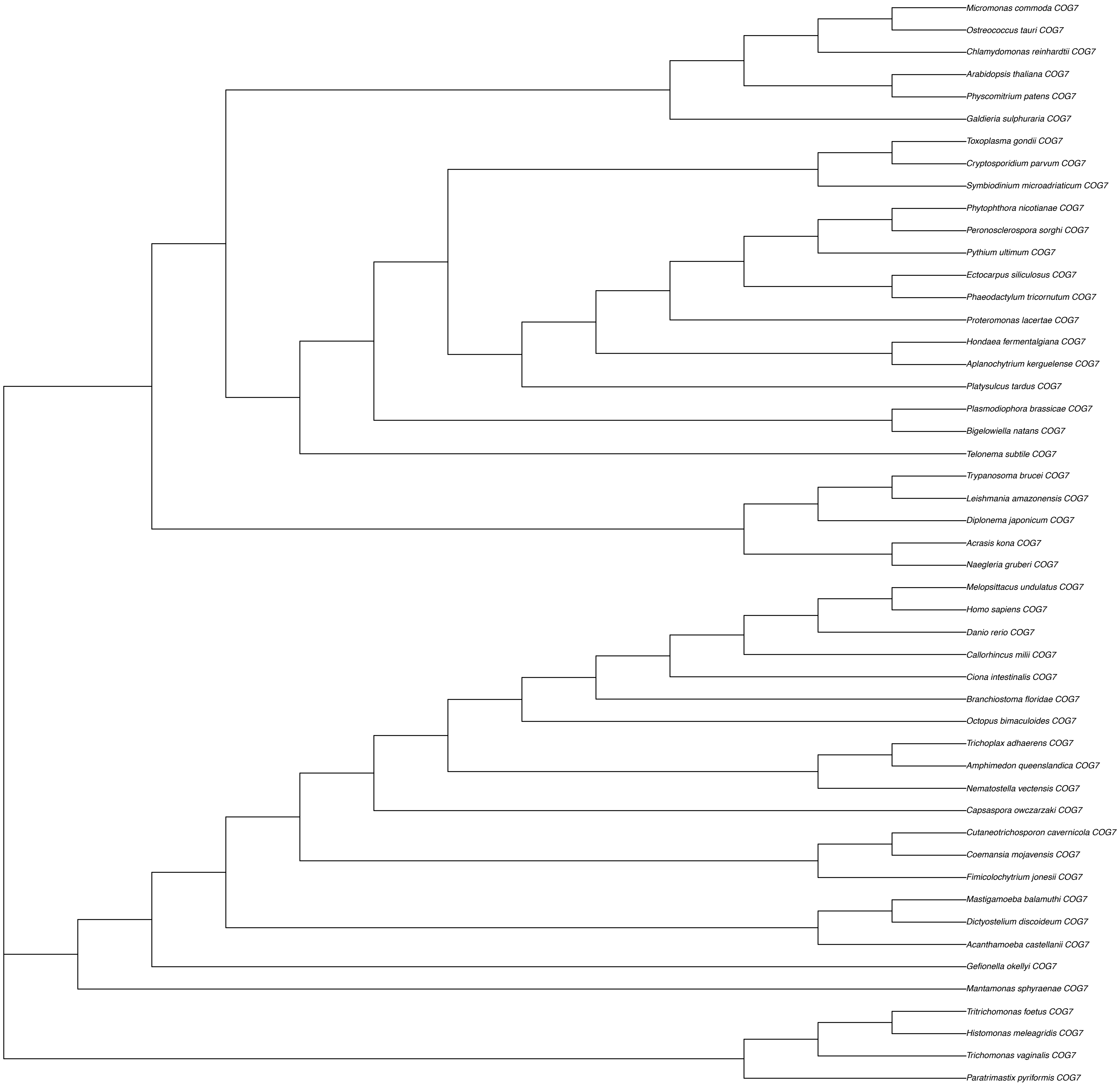

### Supplementary Figure 2h (COG8)

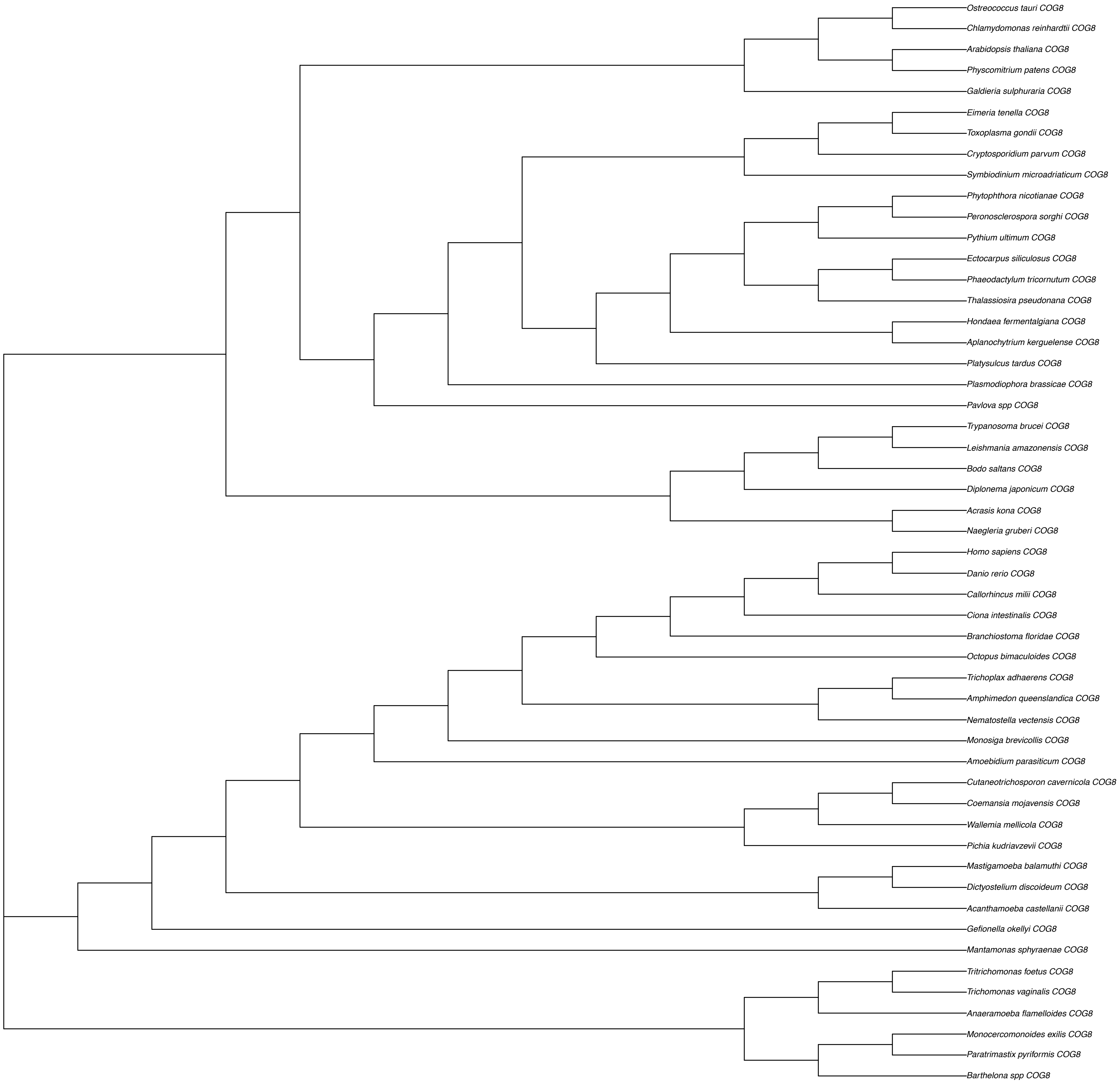

### Supplementary Figure 2i (Backbone Species tree Phylogeny)

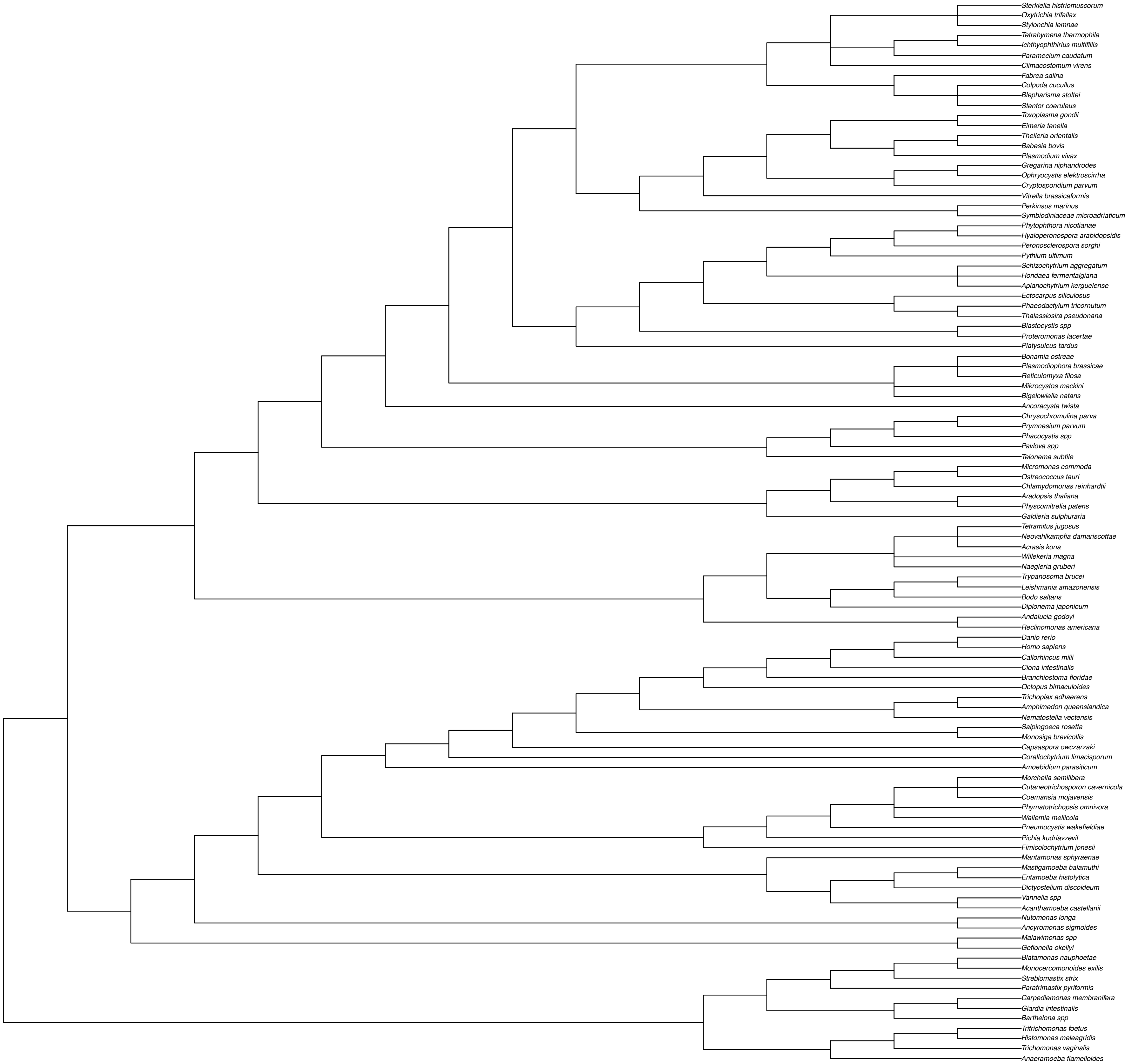
