## Supplementary Figure 3 for "Loss of Golgi stack morphology is reflected in COG complex evolution across eukaryotes"

### Supplementary Figure 3a (COG1)

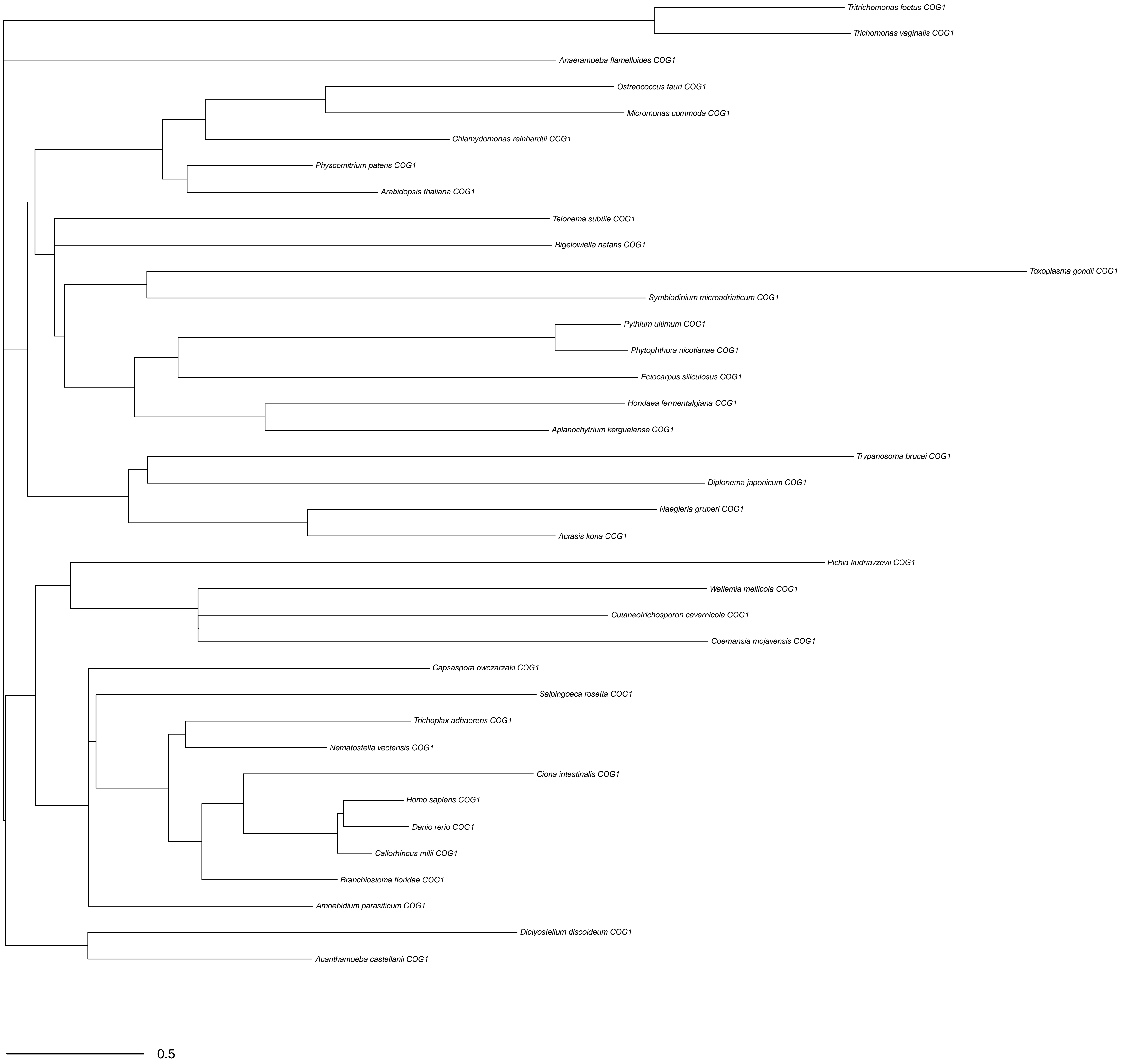

### Supplementary Figure 3b (COG2)

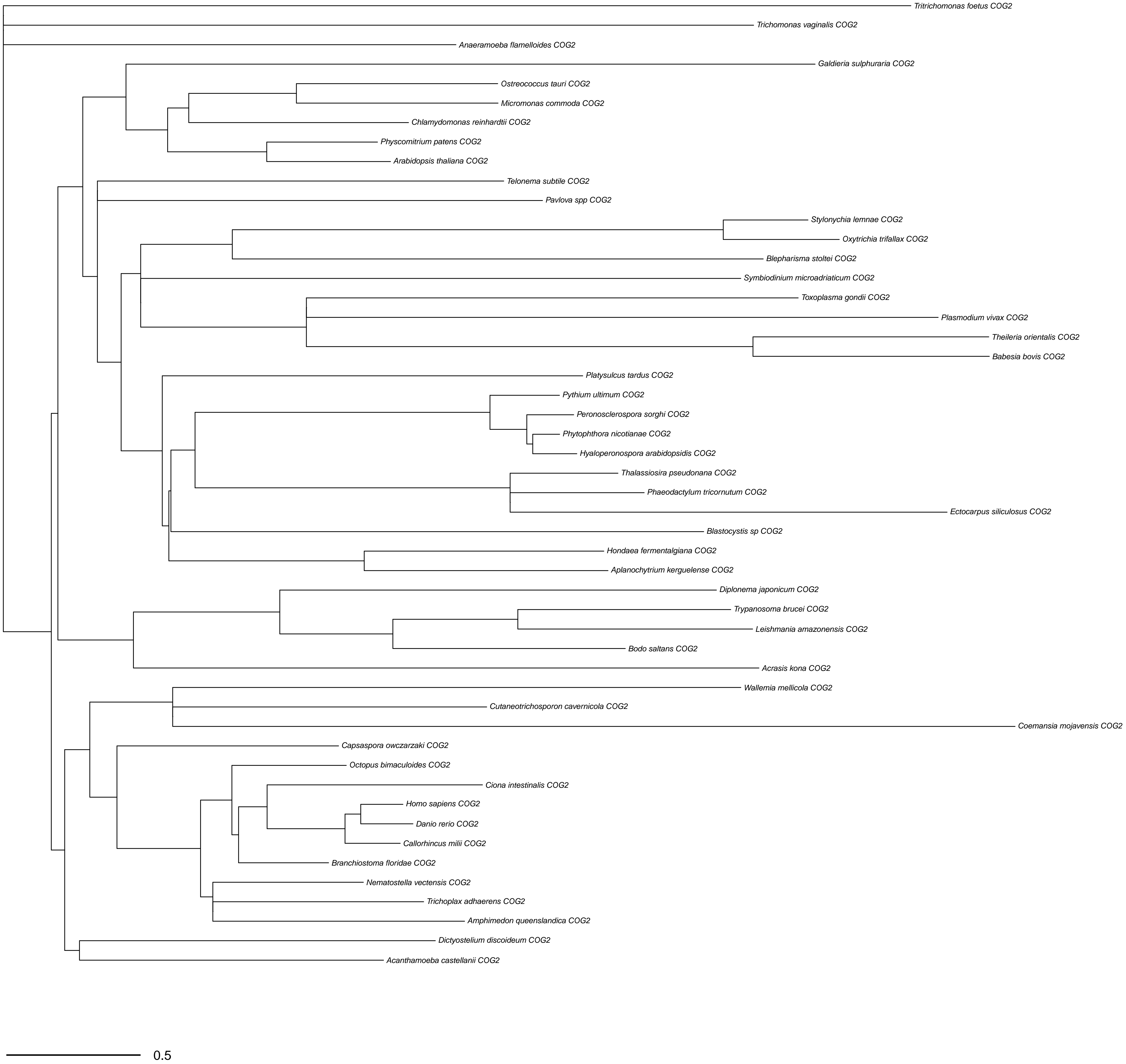

### Supplementary Figure 3c (COG3)

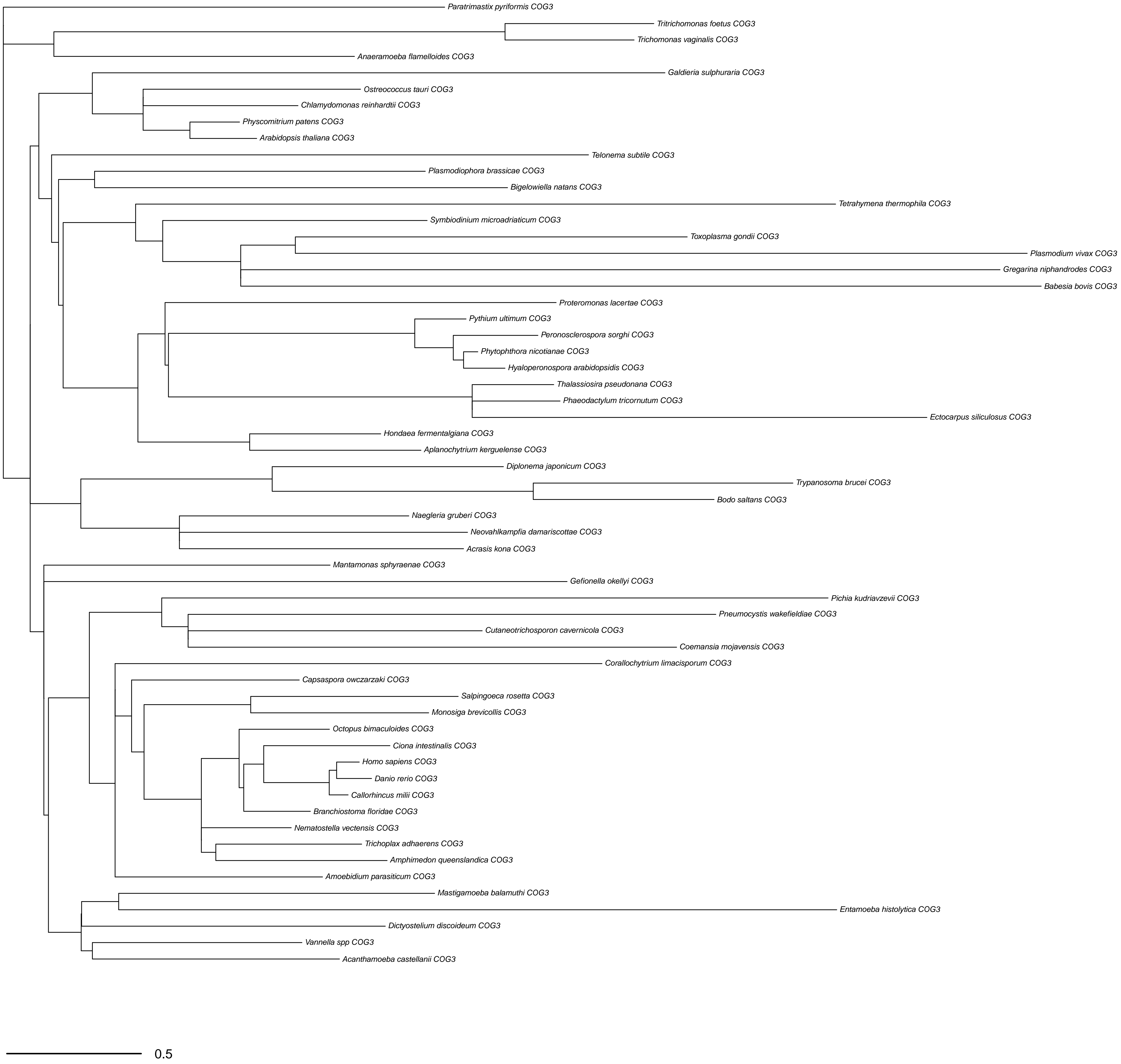

### Supplementary Figure 3d (COG4)

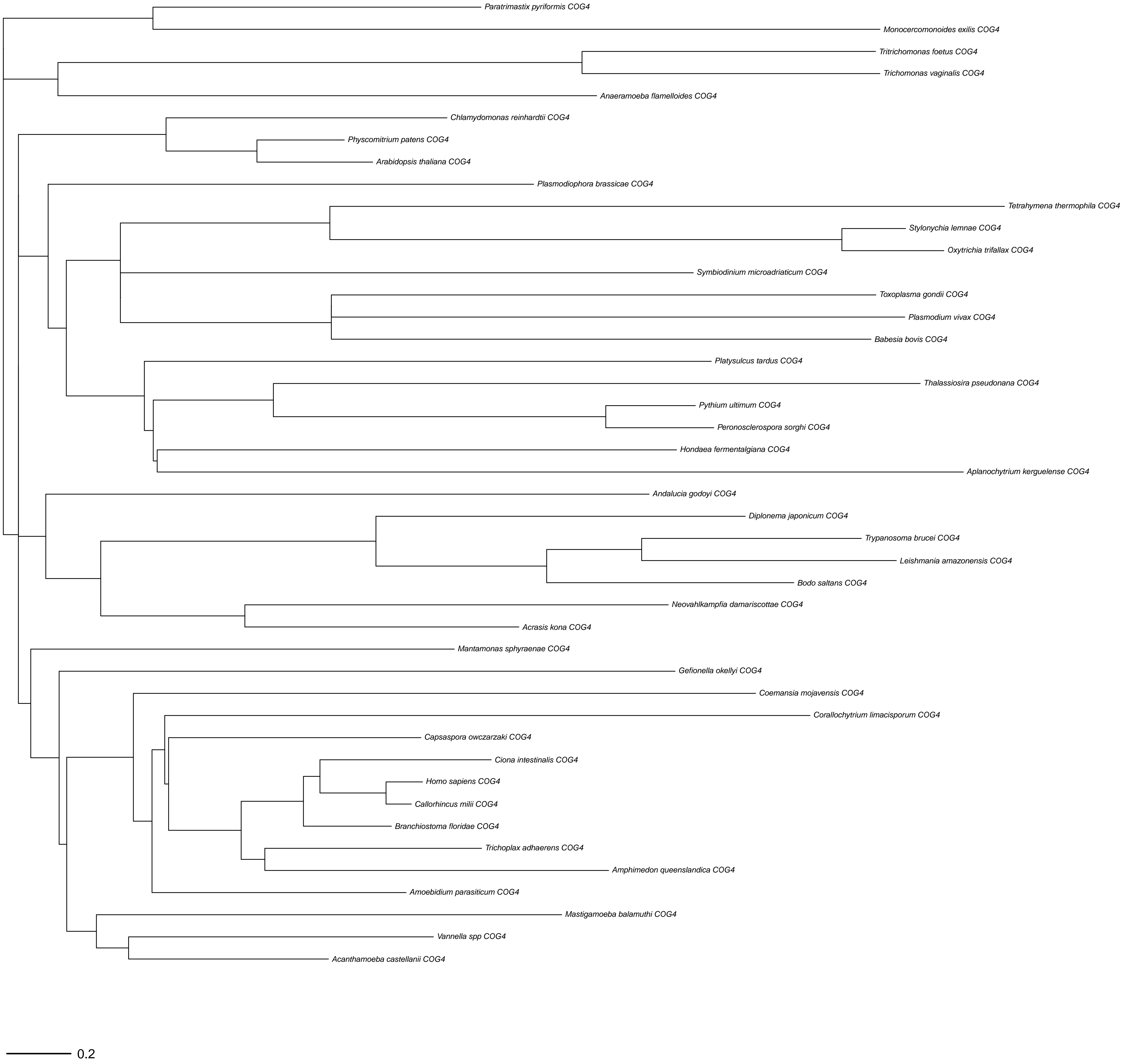

### Supplementary Figure 3e (COG5)

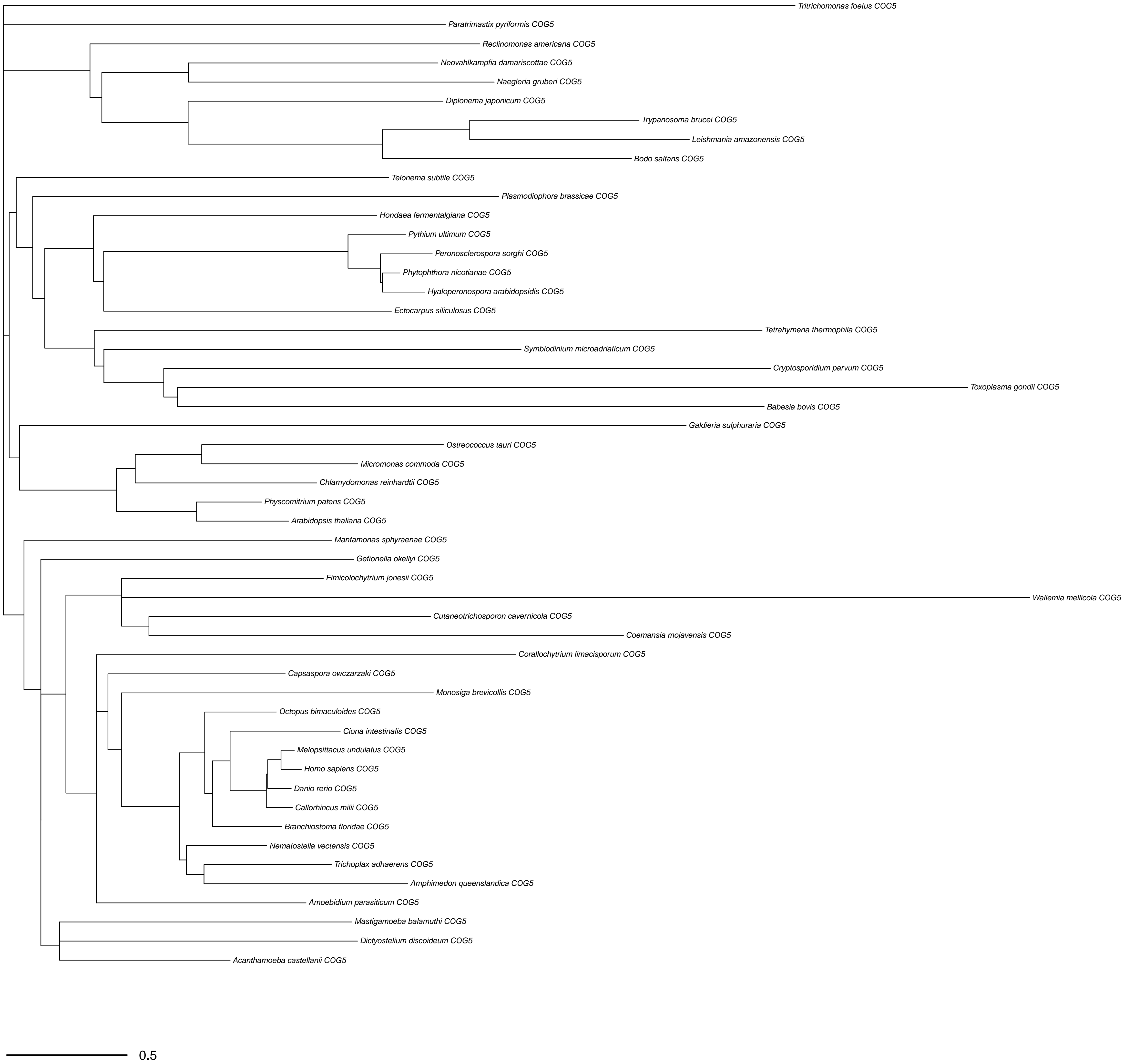

### Supplementary Figure 3f (COG6)

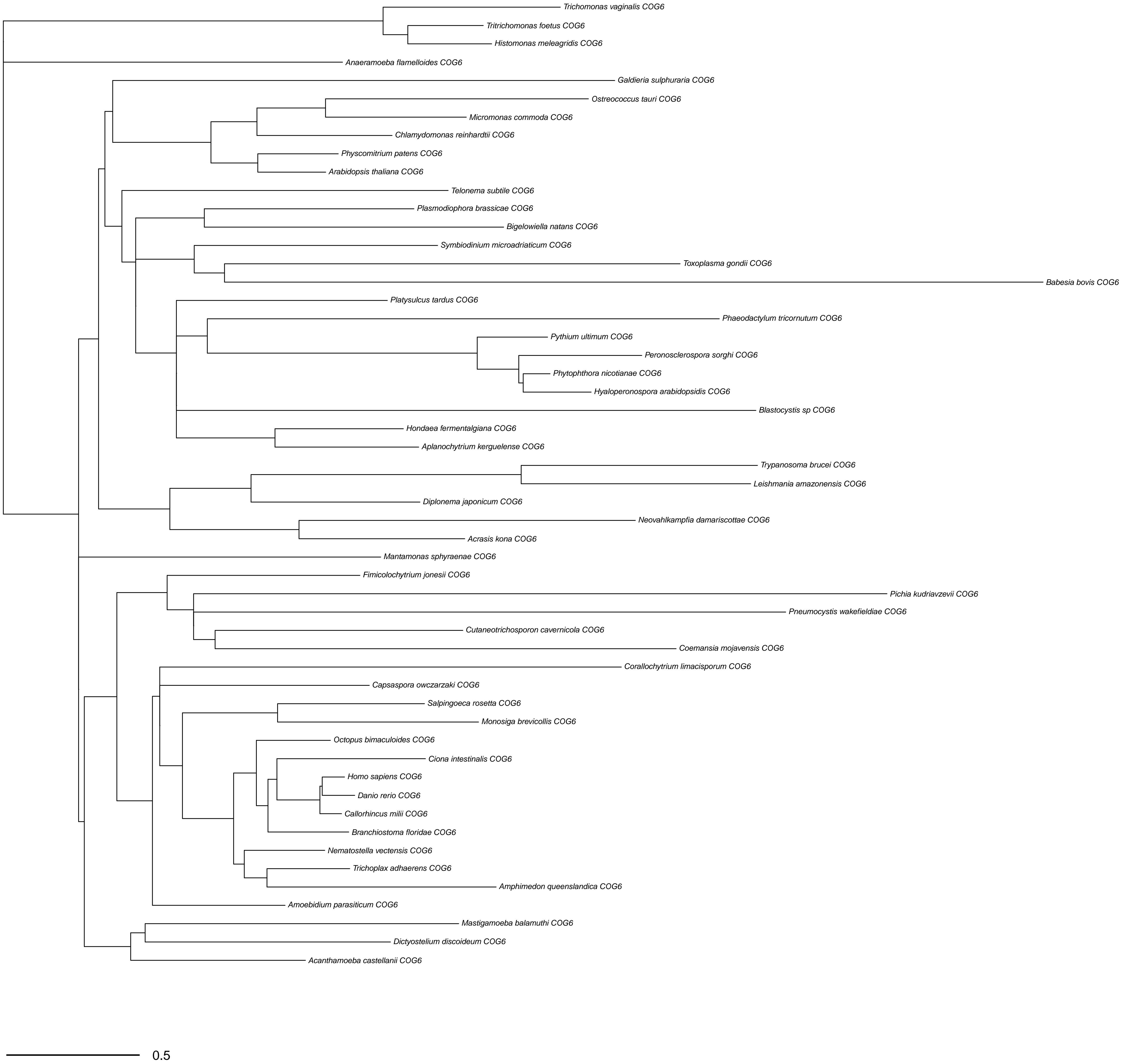

### Supplementary Figure 3g (COG7)

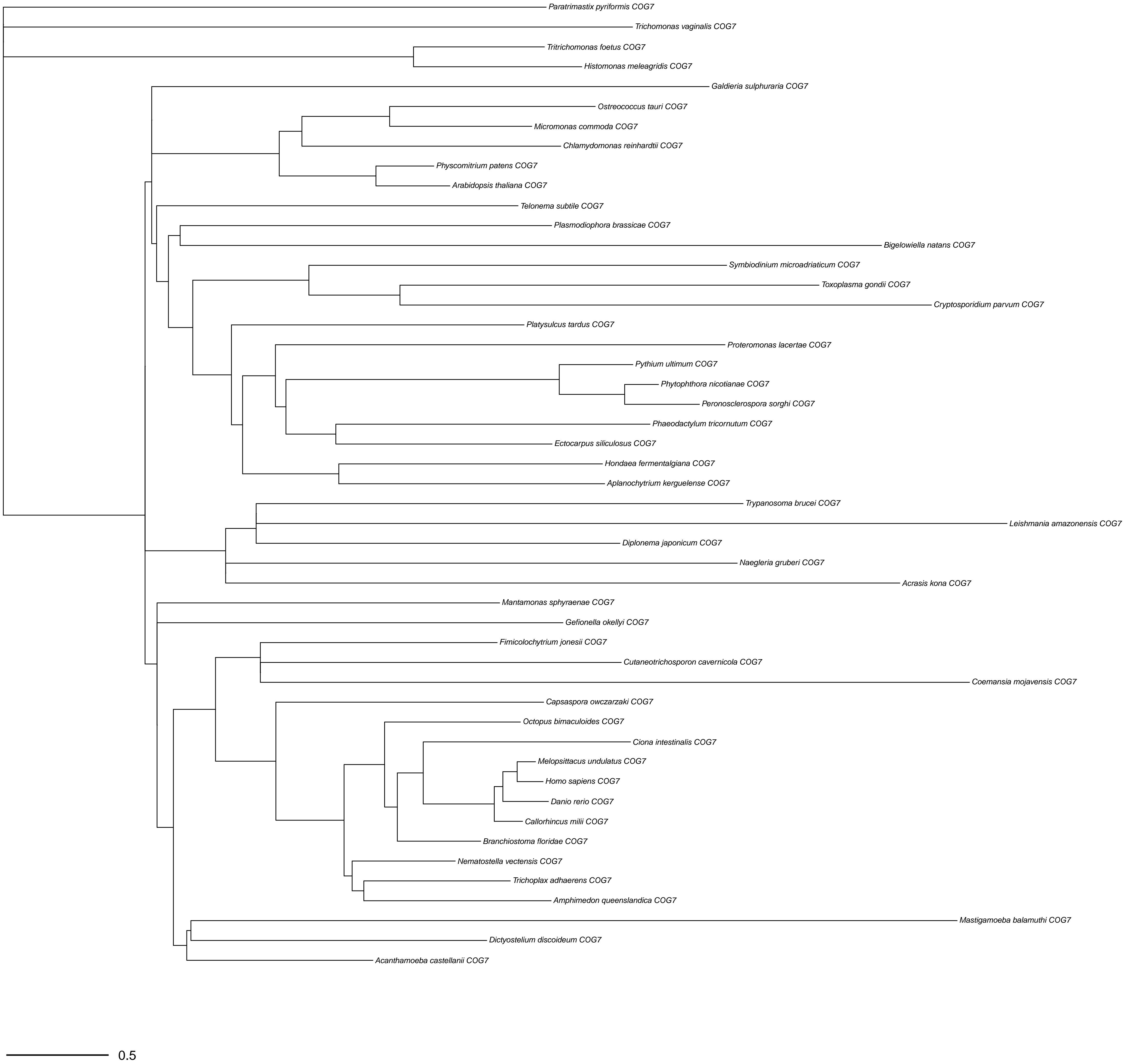

### Supplementary Figure 3h (COG8)

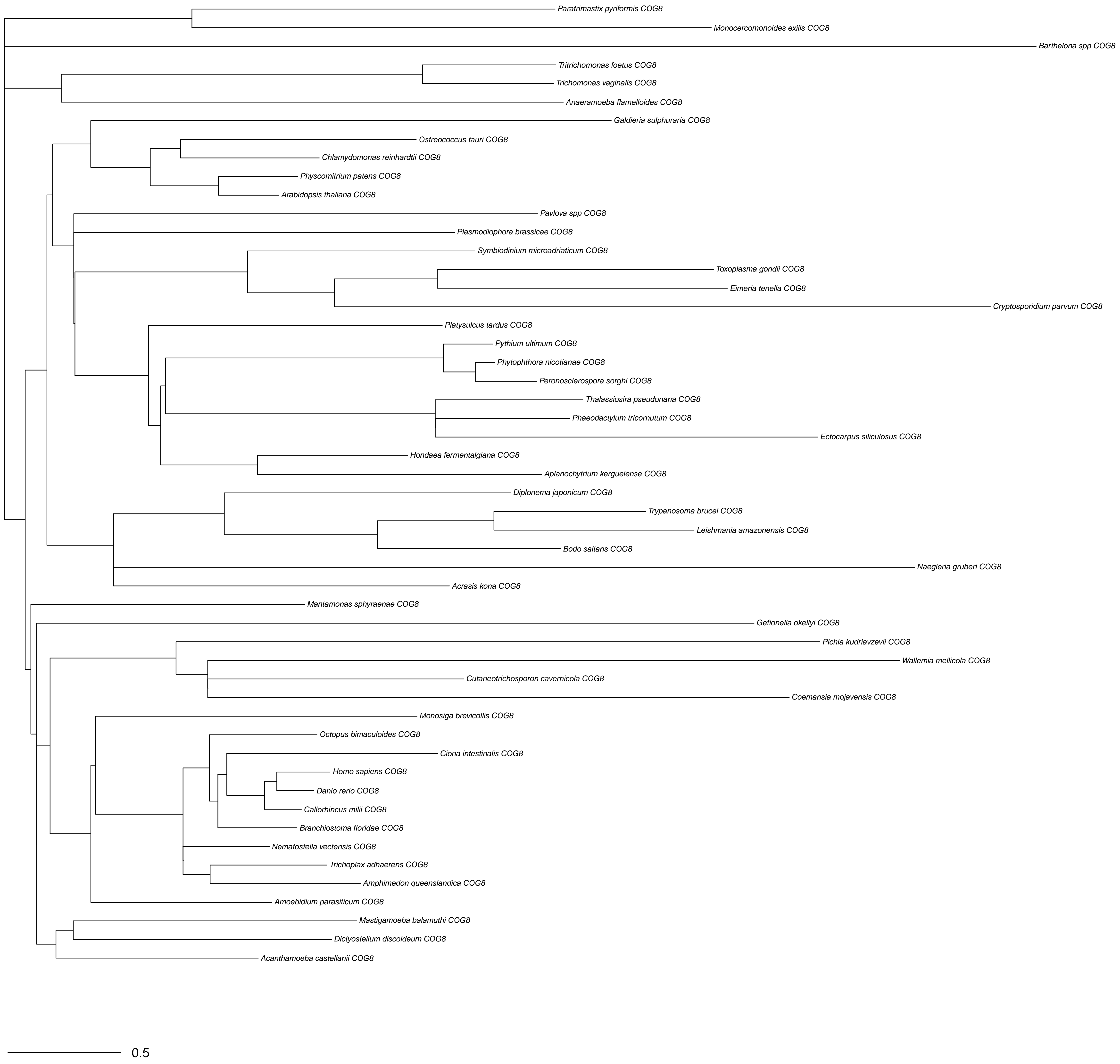
