## Supplementary File for "Loss of Golgi stack morphology is reflected in COG complex evolution across eukaryotes"

### Supplementary Figure 4

**A**

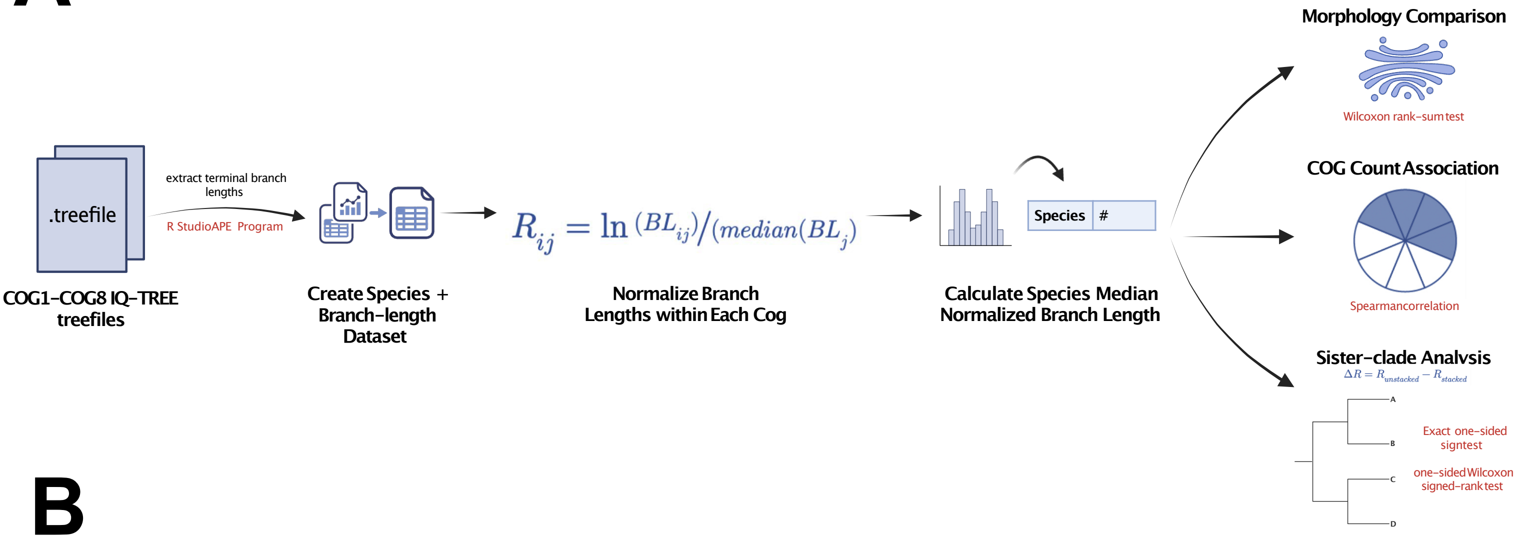


**B**

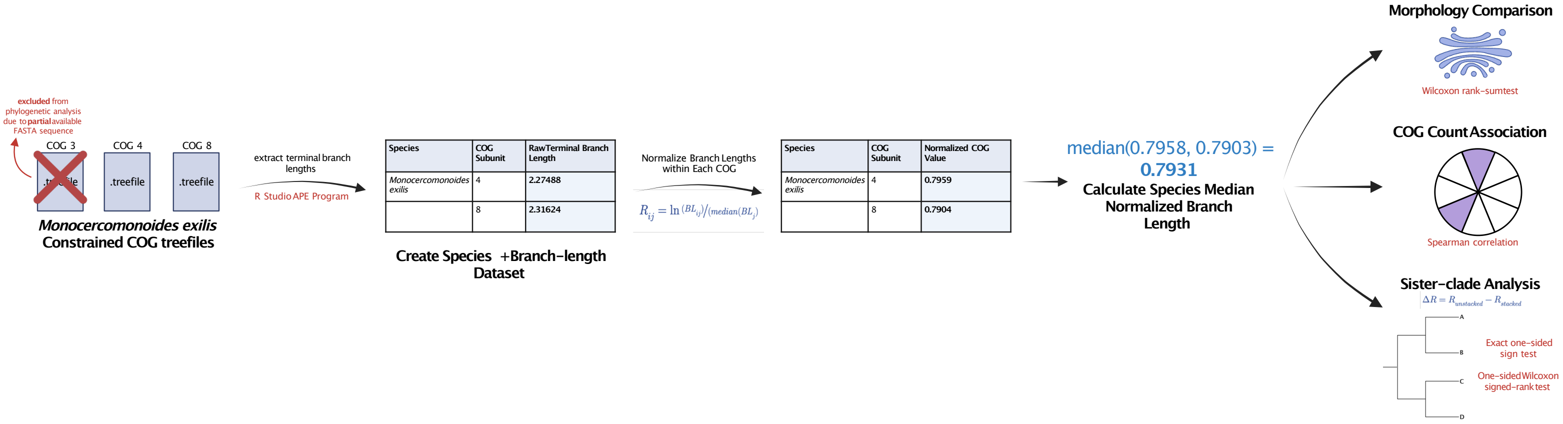


| Species | COG Subunit | Raw Terminal Branch Length |
|---|---|---|
| *Monocercomonoides exilis* | 4 | **2.27488** |
| | 8 | **2.31624** |

| Species | COG Subunit | Normalized COG Value |
|---|---|---|
| *Monocercomonoides exilis* | 4 | **0.7959** |
| | 8 | **0.7904** |
